# FastFIB: Self-Supervised Denoising Accelerates Volume FIB-SEM and Enables Finer Spatial Sampling

**DOI:** 10.64898/2026.12.03.771107

**Authors:** Jose Inacio Costa-Filho, Elliott Somerville, Tom Kirchhausen

## Abstract

High-pressure freezing/freeze substitution combined with focused ion beam–scanning electron microscopy (FIB-SEM) provides three-dimensional views of cellular ultrastructure at nanometer resolution, but slow acquisition limits routine imaging at fine voxel sampling. We developed FastFIB, a self-supervised denoising pipeline that exploits simultaneously acquired, noisy secondary-electron (SE) and backscattered-electron (BSE) images in a Noise2Noise framework to generate high-quality BSE-like images from paired SE and BSE data. FastFIB permits 10- to 100-fold shorter pixel dwell times and routinely increases the effective acquisition rate approximately 30-fold at conventional 8 × 8 × 8- or 5 × 5 × 5-nm sampling, increasing imaging throughput while making cellular-scale imaging at 2 × 2 × 1-nm sampling practical.

Applied to mammalian cells, FastFIB imaging at 2 × 2 × 1-nm sampling resolved microtubule lumens, polygonal clathrin lattices on coated pits and vesicles, and extended hexagonal lattices within flat endosomal clathrin patches. These lattices showed no spatial association with intraluminal-vesicle buds. FastFIB also revealed vesicle clusters at endoplasmic reticulum exit sites and complete Golgi assemblies with membrane continuities between adjacent stacks but no obvious connections between cisternae within individual stacks. Morphologically distinctive ectosomes occurred extracellularly and within endosomes. Ectosome budding profiles were observed at the plasma membrane but not at endosomal membranes, consistent with their origin at the cell surface and subsequent internalization.

**SUMMARY:** FastFIB combines rapid, low-dose FIB-SEM acquisition with self-supervised Noise2Noise denoising of simultaneously acquired secondary-electron and backscattered-electron images. It increases effective acquisition rates approximately 30-fold at conventional 8 × 8 × 8- or 5 × 5 × 5-nm sampling and makes cellular-scale imaging at 2 × 2 × 1-nm sampling practical. At this finer sampling, FastFIB resolves microtubule lumens, polygonal clathrin coats, and extended hexagonal clathrin lattices on endosomes that show no preferential spatial association with intraluminal-vesicle budding. It also resolves vesicular endoplasmic reticulum exit sites and complete Golgi assemblies with membrane continuities between adjacent stacks but no obvious connections between cisternae within individual stacks. Morphologically distinctive ectosomes bud from the plasma membrane but not from endosomal membranes, consistent with subsequent internalization of ectosome-like vesicles found within endosomes. FastFIB thus enables examination of nanoscale ultrastructure within complete cellular volumes.

## INTRODUCTION

Advances in volume electron microscopy have transformed the study of cellular architecture by permitting three-dimensional visualization at nanometer resolution. Cryo-electron tomography (cryo-ET) of unstained, vitrified specimens resolves macromolecular structures *in situ* at a level of detail generally inaccessible to other forms of cellular imaging (1, 2). Most cellular applications, however, require thin lamellae, typically 100–200 nm thick, restricting observations to selected regions and limiting their cellular context (1, 3). Focused ion beam–scanning electron microscopy (FIB-SEM) of specimens preserved by high-pressure freezing and freeze substitution (HP-FS) complements cryo-ET by providing near-isotropic imaging of much larger cellular volumes (1, 2). It captures complete organelles and membrane systems, revealing spatial relationships difficult to establish from individual thin sections or restricted tomograms (1). Automated segmentation methods, including COSEM and Automated Segmentation of intracellular Structures in Electron Microscopy (ASEM), facilitate analysis of these extensive datasets but do not address the time required for their acquisition (3, 4).

Acquisition speed remains a principal limitation of FIB-SEM (2, 5). Conventional protocols seek to maximize the signal-to-noise ratio (SNR) by collecting sufficient electrons from each voxel. Imaging a typical mammalian cell at 5-nm isotropic sampling can require a day or more (1, 4, 5). Sampling at 5–8 nm permits recognition of large organelles and tracing of their limiting membranes but remains insufficient to resolve many membrane-remodeling intermediates, thin cytoskeletal elements, and macromolecular assemblies (3, 4). Increasing the sampling density from 5 × 5 × 5 to 2 × 2 × 1 nm could reveal these finer structures but increases the number of voxels per unit volume approximately 31-fold, making routine cellular-scale acquisition impractical under conventional high-SNR conditions.

We reasoned that acquisition could instead be accelerated by shortening the pixel dwell time. At a fixed beam current, shorter dwell times reduce electron counts per voxel and thus SNR. Increasing beam current can compensate for this loss but may enlarge the electron probe, compromising spatial resolution (6), while retaining the irradiation burden. We therefore pursued the opposite strategy: accept reduced electron counts and SNR, then recover structural information computationally.

Modern cross-beam FIB-SEM instruments can simultaneously record secondary-electron (SE) and backscattered-electron (BSE) images from each freshly milled surface (4, 7). At short dwell times, both images become noisy but retain shared information about the underlying ultrastructure, with largely independent noise. We therefore developed FastFIB, a computational approach that exploits these paired observations in a self-supervised Noise2Noise framework (8) to generate high-quality BSE-like images from rapidly acquired, low-SNR data without high-dose reference images.

Here, using a commercial FIB-SEM instrument, we show that FastFIB permits pixel dwell times up to 100-fold shorter and routinely increases the effective acquisition rate by approximately 30-fold at 8 × 8 × 8- or 5 × 5 × 5-nm sampling without modifying the microscope. This acceleration increases throughput at conventional sampling and largely offsets the 31-fold increase in voxel number required for 2 × 2 × 1-nm sampling, making cellular-scale imaging at this finer sampling practical.

The resulting datasets resolve microtubule lumens, polygonal clathrin lattices on coated pits and vesicles, and extended hexagonal lattices within flat endosomal clathrin patches. The endosomal lattices show no preferential spatial association with intraluminal-vesicle budding. We also distinguish ectosomes budding from the plasma membrane from smaller endosomal intraluminal vesicles and identify ectosome-like vesicles within endosomes, consistent with their internalization from the cell surface.

We previously used FastFIB-denoised volumes to show that mammalian endoplasmic reticulum exit sites (ERES) include vesicle-rich domains adjacent to flattened regions of the ER (7). At fine sampling, structures that appear tubular can resolve into clusters of closely apposed vesicles. In that JCB report, FastFIB was identified only as the denoising procedure used to generate the data; its performance and general applicability were not established. Subsequent targeted *in situ* cryo-electron tomography resolved COPII- and COPI-coated vesicles at unperturbed human ERES, independently supporting our volume FIB-SEM analysis (9). Whereas cryo-ET establishes coat architecture within selected lamellae, volume FIB-SEM reveals that ERES occur throughout cells rather than exclusively near the ER–Golgi intermediate compartment (ERGIC). The present study establishes the performance and broader applicability of FastFIB.

The mammalian Golgi apparatus forms a ribbon of interconnected stacks, but previous volume electron-microscopy studies have not systematically established the extent of membrane continuity throughout complete Golgi assemblies (10–13). FastFIB imaging at 2 × 2 × 1-nm sampling allowed us to examine numerous complete juxtanuclear Golgi assemblies and identify membrane continuities between adjacent stacks, apparently involving corresponding medial or trans cisternae. Together, these observations demonstrate how FastFIB combines fine structural sampling with cellular-scale context to examine membrane architecture and organelle organization.

## RESULTS

### Rationale and design of FastFIB

Cellular-scale FIB-SEM has conventionally been acquired at 8 × 8 × 8- or 5 × 5 × 5-nm sampling because acquisition times become prohibitive at finer sampling. We developed FastFIB to overcome this limitation without modifying the microscope. The approach exploits the simultaneous acquisition of secondary-electron (SE) and backscattered-electron (BSE) images from each freshly milled surface. The SE detector provides predominantly surface-sensitive contrast, whereas the BSE detector emphasizes compositional contrast generated by heavy-metal staining. Although their contrast mechanisms differ, both detectors record the same underlying cellular structures.

At short dwell times, reduced electron counts make both detector signals noisy. Because their noise is largely independent, the paired images provide complementary noisy observations of the specimen. A self-supervised three-dimensional U-Net, trained in a Noise2Noise framework, recovers the structural information shared by the two images while suppressing detector-specific noise (Fig. 1). The network predicts a BSE-like image from the corresponding SE image using registered pairs acquired simultaneously from each milling plane. For data sampled at 2 × 2 × 1 nm, we added a training stage in which the network output was blurred with a Gaussian kernel of variable width before evaluating the Noise2Noise loss (Fig. 1C.2). This procedure encourages the network to generate sharper predictions that compensate for the imposed blur. Once trained, FastFIB generates denoised or, where applicable, denoised and deblurred BSE-like volumes from SE images alone, without requiring high-dose reference images (Fig. 1D). The network architecture, image registration, training procedure, and inference workflow are described in Materials and Methods.

**Figure 1.**
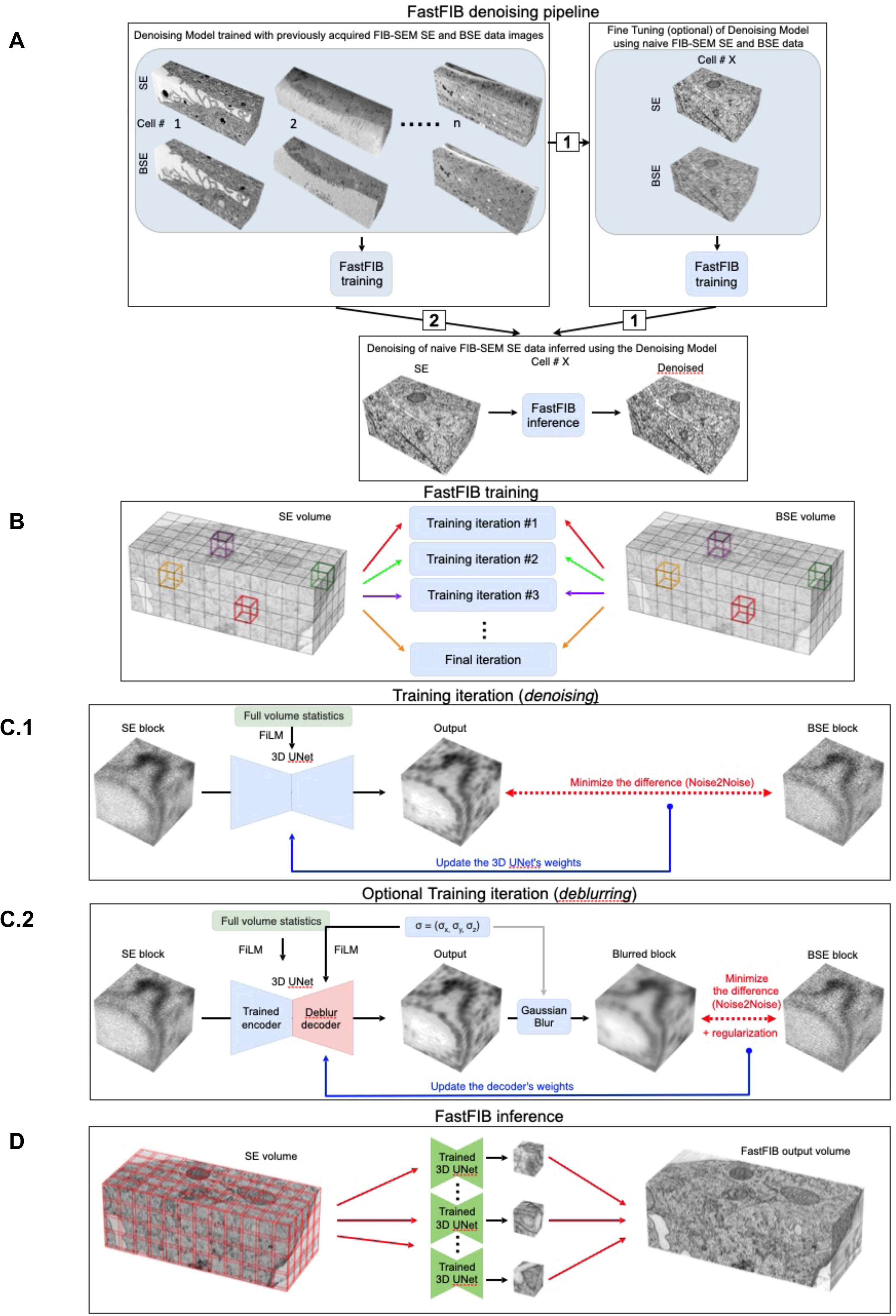
FastFIB training and inference workflow. **(A)** Pretraining, fine-tuning and inference (left panel). Two baseline models were pretrained on paired SE and BSE volumes: one using 10 datasets acquired at 5 × 5 × 5-nm sampling and the other using 25 datasets acquired at 2 × 2 × 1-nm sampling and resampled onto a 1 × 1 × 1-nm grid. When paired SE and BSE volumes are available from a new experiment, the corresponding pretrained model can be fine-tuned using these data (right panel). Inference requires only the SE volume to generate a denoised output (bottom panel). **(B)** FastFIB training. Paired SE and BSE volumes are divided into matching, overlapping 3D blocks. Corresponding blocks (colored boxes) are selected randomly at each training iteration (#1, #2, etc.). Training continues for a fixed number of iterations sufficient for convergence of the training loss. **(C.1)** Denoising training iteration. An SE block is passed through a 3D U-Net whose feature maps are conditioned by (FiLM) (41) using the voxel-intensity mean and standard deviation of the complete SE volume (full-volume statistics). Following the Noise2Noise strategy, the difference between the network output and the corresponding BSE block defines the loss used to update the U-Net weights. No high-SNR reference image is required. **(C.2)** Optional deblurring training iteration. For data acquired at 2 × 2 × 1-nm sampling, the encoder of the trained denoising U-Net is frozen, and its feature maps are passed to a separate deblurring decoder(FiLM) (41) conditions the decoder on the full-volume statistics and Gaussian widths σ = (σx, σy, σz), randomly selected for each block between 0 and 6. The decoder output is blurred with a 3D Gaussian kernel of width σ before comparison with the corresponding BSE block. A regularization term penalizes differences between the decoder output at σ = 0 and the denoised output, limiting artifacts. Only the decoder weights are updated. Applying the loss after blurring encourages the decoder to produce an output sharper than the BSE target. Gaussian blurring is omitted during inference. **(D)** FastFIB inference. The SE volume is divided into overlapping blocks (red grid), each processed by the trained network. The central regions of the output blocks are reassembled using Gaussian-weighted blending to minimize boundary discontinuities. (FiLM) (41) conditioning promotes consistency across blocks, while weighted blending suppresses visible seams in the reconstructed volume.

FastFIB thus accepts reduced electron counts and SNR at short dwell times and recovers structural information computationally. As demonstrated below, under routine conditions, dwell times could be reduced 50-fold, yielding an approximately 30-fold increase in effective acquisition rate while preserving interpretable ultrastructure. This gain increases throughput at conventional sampling and largely offsets the greater number of voxels required for cellular-scale imaging at 2 × 2 × 1 nm.

### FastFIB enables rapid FIB-SEM imaging while preserving ultrastructural detail

We evaluated whether FastFIB could recover interpretable ultrastructure from rapidly acquired, low-dose datasets. We acquired paired SE and BSE images at 8 × 8 × 8- and 5 × 5 × 5-nm sampling, reducing pixel dwell times from the standard 10 µs to 1 or 0.2 µs at constant beam current. At 2 × 2 × 1-nm sampling, we examined dwell times of 1, 0.5, and 0.1 µs, combining denoising with deblurring. At all three sampling intervals, FastFIB substantially reduced noise and restored membrane contrast and structural detail (Fig. 2). At conventional sampling, images acquired at 1 and 0.2 µs approached the visual quality of those acquired at 10 µs. At 0.1 µs, recognizable ultrastructure was also recovered at conventional sampling, although image quality was lower (not shown). At 2 × 2 × 1-nm sampling, FastFIB produced interpretable images at all three dwell times, including 0.1 µs. Intensity profiles along selected lines confirmed substantial suppression of intensity fluctuations. Plasma membrane contours, endoplasmic reticulum cisternae, and mitochondrial membranes remained distinguishable, with no obvious loss of structural detail or membrane continuity.

**Figure 2.**
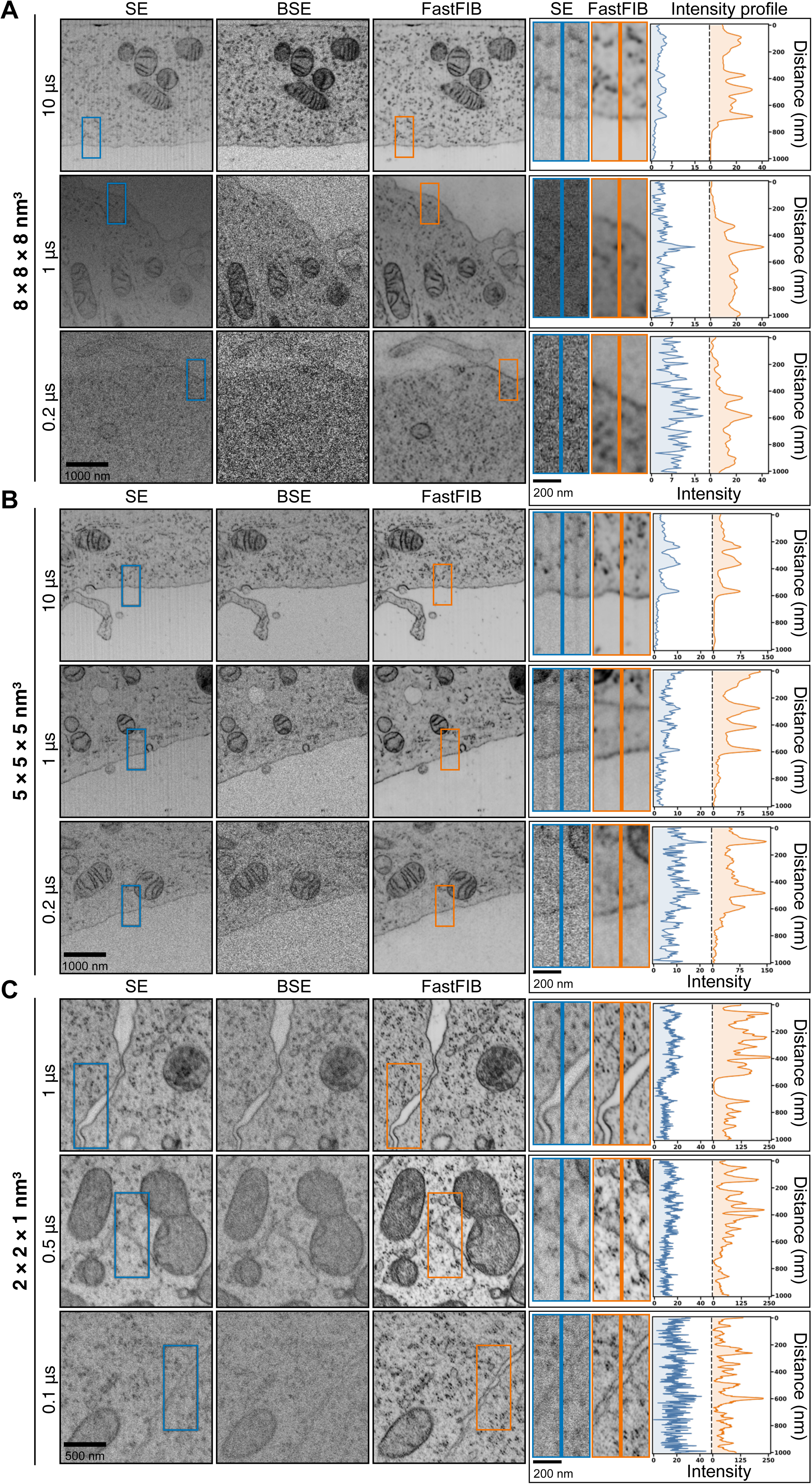
Effect of dwell time on image quality and FastFIB denoising. Representative planes from different regions of FIB-SEM volumes of SVGA-1, SVGA-2 and SVGA-3 prepared by high-pressure freezing/freeze substitution (HPFS) and acquired at **(A)** 8 × 8 × 8-, **(B)** 5 × 5 × 5-, or **(C)** 2 × 2 × 1-nm sampling, respectively, each shown as a separate set. Images acquired at 2 × 2 × 1-nm sampling were interpolated onto a 1 × 1 × 1-nm grid before FastFIB processing. Within each set (rows, top to bottom), pixel dwell times were 10, 1, and 0.2 µs for 8 × 8 × 8- and 5 × 5 × 5-nm sampling; at 0.1 µs, recognizable ultrastructure was also recovered at conventional sampling, although image quality was lower (not shown). The pixel dwell times were 1, 0.5, and 0.1 µs for 2 × 2 × 1-nm sampling. Electron-beam current was constant within each set but differed between sets (Table S2). From left to right, panels show the original SE images, corresponding BSE images, FastFIB-processed images, and intensity profiles along the indicated five-pixel-wide lines in the BSE and FastFIB images, plotted on identical scales. The profiles illustrate the substantial reduction in noise after FastFIB processing. Decreasing dwell time progressively increased noise in both detector signals, reducing contrast and obscuring structural detail. FastFIB restored contrast and structural features at shorter dwell times and substantially reduced streaking artifacts present in the SE images, which were relatively minor in the examples shown. At 2 × 2 × 1-nm sampling, FastFIB processing included both denoising and deblurring. Scale bars: 200 nm and 1 µm, as indicated.

Direct comparisons with matched high-dose reference images were not possible because our instrument could not image the same region sequentially at different dwell times, and repeated electron-beam exposure progressively degraded the specimen. We therefore assessed image quality using established ultrastructural landmarks rather than pixel-by-pixel comparisons with high-dose reference images. Comparable improvements were observed across independent cells and imaging sessions.

Reducing dwell time from 10 to 0.2 µs decreased electron-imaging time per voxel by 50-fold. Instrument overhead from milling, stage motion, and detector synchronization reduced the gain in effective acquisition rate to approximately 30-fold under routine conditions. This acceleration allows the same volume to be acquired approximately 30-fold faster, or a correspondingly larger volume to be imaged in the same time. It also increases the data obtained from each specimen, whose preparation for imaging requires several hours of instrument setup. The complete datasets are available for interactive inspection through Neuroglancer in our public repository.

We further assessed structural fidelity at 2 × 2 × 1-nm sampling using well-characterized subcellular landmarks. Representative planes show a nuclear pore (Fig. S2A), mitochondrion (Fig. S2B), endosome with an electron-dense patch on its limiting membrane and several intraluminal vesicles (Fig. S2C), and clathrin-coated pit at the plasma membrane (Fig. S2D). FastFIB preserved their membrane contours and fine structural features, including the characteristic bristle-like clathrin coat projecting into the cytosol.

Clathrin-coat architecture was particularly clear in consecutive sections spanning 90 nm (Fig. 3A,B). The reconstructed coat contained hexagonal and pentagonal facets, consistent with structures determined by cryo-EM at approximately 0.8-nm resolution (14). FastFIB also resolved two microtubules, one extending approximately parallel to the image plane and the other viewed in cross-section (Fig. 3C,D). Both were barely distinguishable in the original SE image, whereas FastFIB revealed their tubular morphology, including the hollow lumen within a 25–26-nm-diameter cross-section. These established structural features provide morphological benchmarks for assessing FastFIB performance at fine sampling.

**Figure 3.**
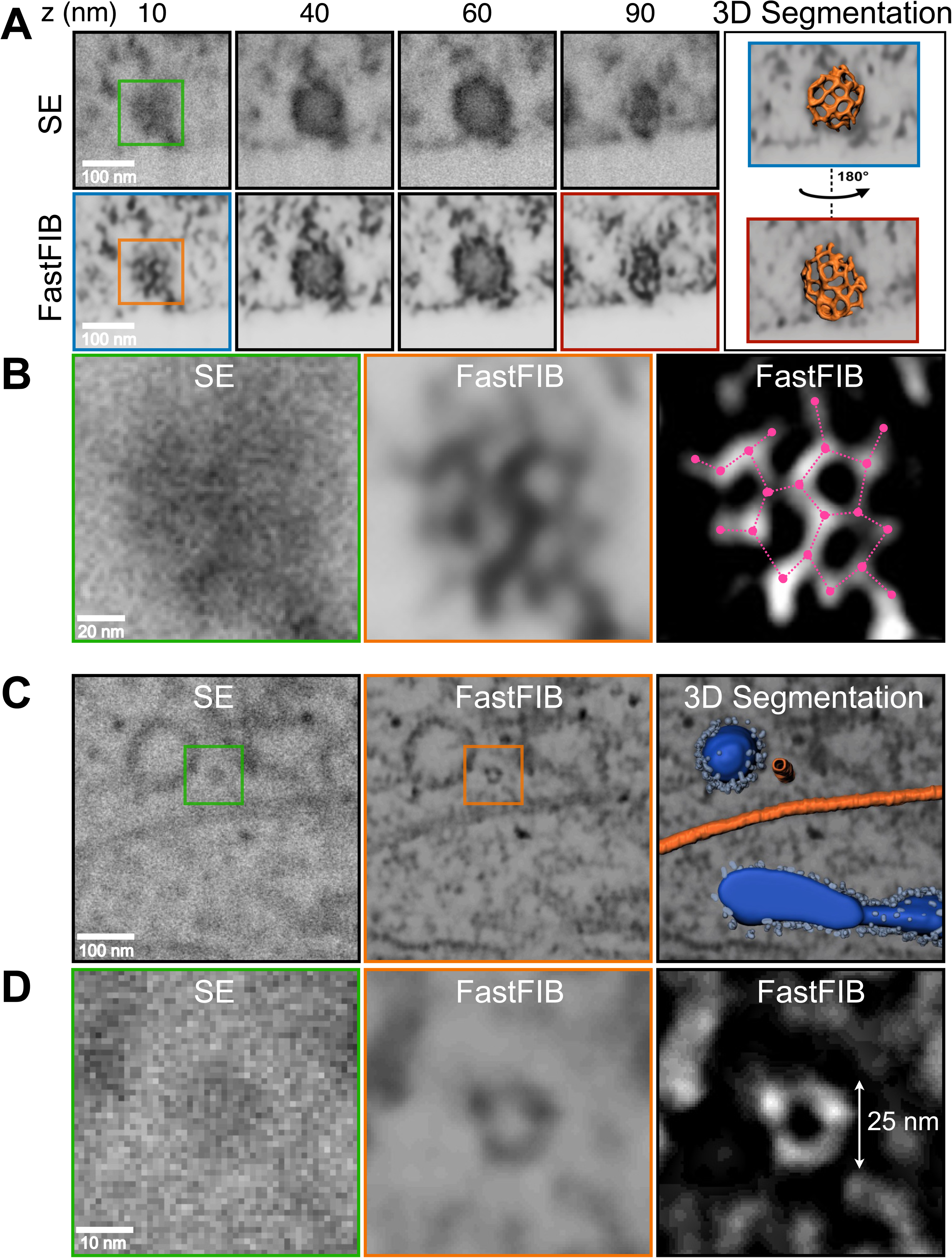
FastFIB resolves fine structural details in FIB-SEM volumes acquired at 2 × 2 × 1-nm sampling. **(A)** Representative XY planes at the indicated depths (10–90 nm) from an FIB-SEM volume of an SVGA-3 cell prepared by high-pressure freezing/freeze substitution (HPFS) and acquired at 2 × 2 × 1-nm sampling. The images show an endocytic clathrin-coated pit, with the characteristic fenestrated clathrin lattice particularly evident in the *en face* view at z = 10 nm. Upper panels show the original SE images; lower panels show the corresponding FastFIB-processed images. Three-dimensional segmentation of the FastFIB-processed clathrin lattice (orange, right) reveals interconnected polygonal facets, shown from two orientations separated by 180°. Scale bars: 100 nm. **(B)** Enlarged views of the boxed regions in **(A)**, showing the original SE image (left), FastFIB-processed image (middle), and the same processed image after contrast adjustment and background subtraction to highlight the clathrin lattice (right). The polygonal lattice, largely obscured by noise in the original SE image, becomes apparent after FastFIB processing. Scale bar: 20 nm. **(C)** Original SE image (left) and corresponding FastFIB-processed image (middle) showing a microtubule in cross-section in the boxed region. Three-dimensional segmentation of the FastFIB-processed volume (right) shows the microtubule (orange) adjacent to the endoplasmic reticulum (blue) with associated ribosomes (light blue), together with a second microtubule (orange) viewed longitudinally. Scale bar: 100 nm. **(D)** Enlarged views of the boxed region in (C), showing the original SE image (left), FastFIB-processed image (middle), and the same processed image after contrast adjustment and background subtraction (right). FastFIB reveals the characteristic hollow cross-section of a microtubule, highlighting the expected 25 nm in diameter, which is difficult to distinguish in the original SE image. Scale bar: 10 nm.

### Quantitative assessment of FastFIB image sharpness

We quantified structural boundary sharpness using the 37–63% edge-transition method previously applied to FIB-SEM data (6). Measurements across all detected edges in the XY planes yielded median transition distances of 4.49 nm for volumes acquired at 5 × 5 × 5-nm sampling, 3.43 nm for volumes acquired at 2 × 2 × 1-nm sampling and resampled onto a 1 × 1 × 1-nm grid, and 2.05 nm after additional deblurring (Fig. S1). Corresponding three-dimensional measurements yielded median distances of 4.24, 3.28, and 1.94 nm, respectively. We report medians because the distributions were heavy-tailed. Thus, finer acquisition sampling yielded sharper structural boundaries, with further sharpening after deblurring. These measurements provide an operational assessment of image sharpness rather than an independent determination of spatial resolution.

### Endosomal clathrin lattices are not spatially associated with intraluminal-vesicle budding

Previous biochemical, genetic, and immuno-EM studies established that the ESCRT-0 component HRS associates with clathrin in flat coats on early endosomes, where these assemblies concentrate ubiquitinated cargo destined for lysosomal degradation (15–18). Their spatial relationship to intraluminal-vesicle (ILV) formation, however, remains uncertain. Sachse et al. (18) reported that clathrin coats were absent from inward-budding profiles, whereas limited serial-section tomography identified buds near coated-domain boundaries, suggesting that ILV formation might occur preferentially near these domains (19).

At 2 × 2 × 1-nm sampling, FastFIB resolved extended polygonal lattices within the electron-dense patches on endosomal limiting membranes (Fig. 4A). These lattices consist predominantly of hexagonal facets, with adjacent vertices separated by approximately 18–19 nm, consistent with clathrin structures determined by cryo-EM (14). While this work was in preparation, correlative cryo-ET independently resolved flat hexagonal clathrin lattices on HRS-positive endosomes (20).

**Figure 4.**
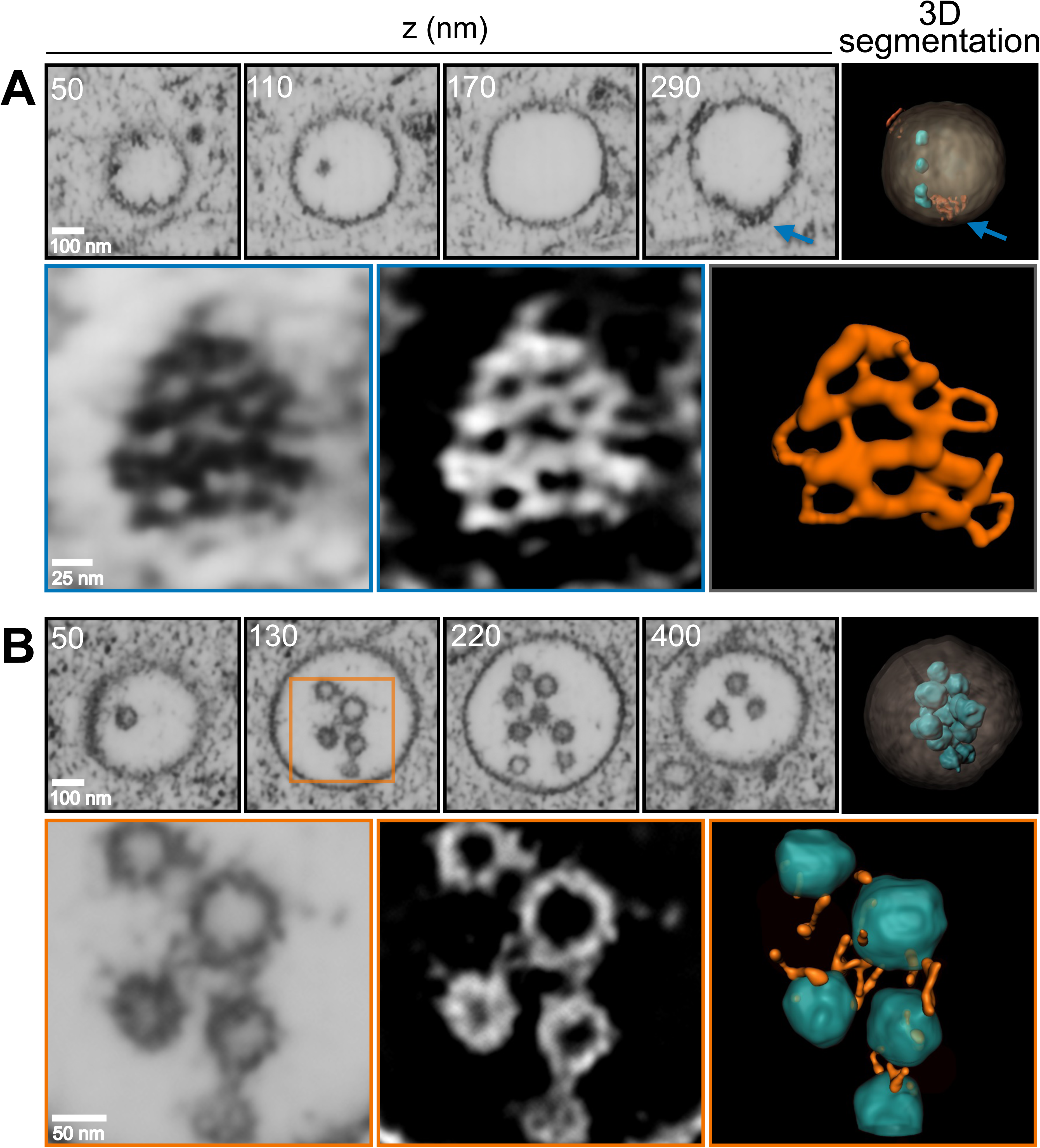
Fine structural details of late endosomes resolved by FastFIB. **(A)** Representative planes at the indicated z positions from an FIB-SEM volume of an SVGA-3 cell prepared by high-pressure freezing/freeze substitution (HPFS) and acquired at 2 × 2 × 1-nm sampling. The images show a late endosome with an electron-dense flat patch on the cytosolic face of its limiting membrane and an intraluminal vesicle (ILV). The blue arrow indicates the viewing direction of the enlarged region, which includes a contrast-adjusted, background-subtracted image used for manual segmentation. This view reveals the fenestrated appearance of the patch, consistent with a flat hexagonal clathrin lattice. Three-dimensional reconstructions (right) show the patch and four ILVs (blue) within the endosome. Scale bars: 25 and 100 nm, as indicated. **(B)** Representative planes at the indicated z positions from another late endosome in the SVGA-3 FIB-SEM volume, highlighting filamentous connections between ILVs. Enlarged views (lower panels) include a contrast-adjusted, background-subtracted image used for manual segmentation. Three-dimensional reconstructions (right) show the ILVs (blue) and their connecting structures (orange). Scale bars: 50 and 100 nm, as indicated.

We examined the spatial relationship between clathrin patches and ILV budding in larger FIB-SEM volumes from HeLa (21) and SVG-A cells, acquired at 5 × 5 × 5-nm sampling and a 10-µs dwell time before the development of FastFIB (see online repository). Although these volumes did not resolve the clathrin lattice, they readily distinguished electron-dense patches, ILV buds, and completed ILVs. We identified candidate endosomes by direct inspection or with the aid of our ASEM segmentation pipeline (4) and examined each in three dimensions. Early endosomes typically contained one or two clathrin patches, zero to two ILV buds, and variable numbers of completed ILVs (mean diameter, approximately 58 nm). Of 25 budding profiles in endosomes containing a detectable patch, only two were within 25 nm of a patch edge; the remaining 23 were 29–275 nm away, and none arose directly beneath a patch. Another 32 ILV buds occurred in 19 endosomes without detectable clathrin patches. Thus, ILV buds occurred throughout the endosomal limiting membrane, with no evident preferential association with clathrin patches.

### High-precision FIB-SEM distinguishes ectosomes from intraluminal vesicles

We used FastFIB imaging at 2 × 2 × 1-nm sampling to examine the origin of extracellular vesicles (ectosomes). Previous studies of activated dendritic cells identified these vesicles but left unresolved whether they form by outward budding from the plasma membrane or by inward budding into endosomes, followed by release upon fusion of multivesicular endosomes with the plasma membrane (reviewed in (22)). We compared extracellular vesicles, plasma membrane budding profiles, and endosomal intraluminal vesicles (ILVs) within intact cellular volumes.

In U2OS cells lacking G3BP1 and G3BP2 (23) and murine dendritic cells (MutuDC) (24) exposed to lipopolysaccharide (LPS), FastFIB revealed numerous extracellular vesicles of relatively uniform size (mean diameter, 122 nm), either budding outward from the plasma membrane or fully released (Fig. 5). These vesicles shared similar curvature and a distinctive electron-dense layer beneath their limiting membrane. Morphologically similar vesicles (mean diameter, 110 nm) were also present within endosomes (Fig. 5), together with smaller ILVs (mean diameter, 58 nm). The ILVs lacked this electron-dense layer and frequently formed clusters connected by short membrane linkers. Budding profiles at endosomal limiting membranes matched the curvature and appearance of the smaller ILVs; none resembled the larger ectosomes. Thus, the distinct morphology and budding profiles of these vesicle populations support ectosome formation at the plasma membrane and suggest that ectosome-like vesicles within endosomes were subsequently internalized.

**Figure 5.**
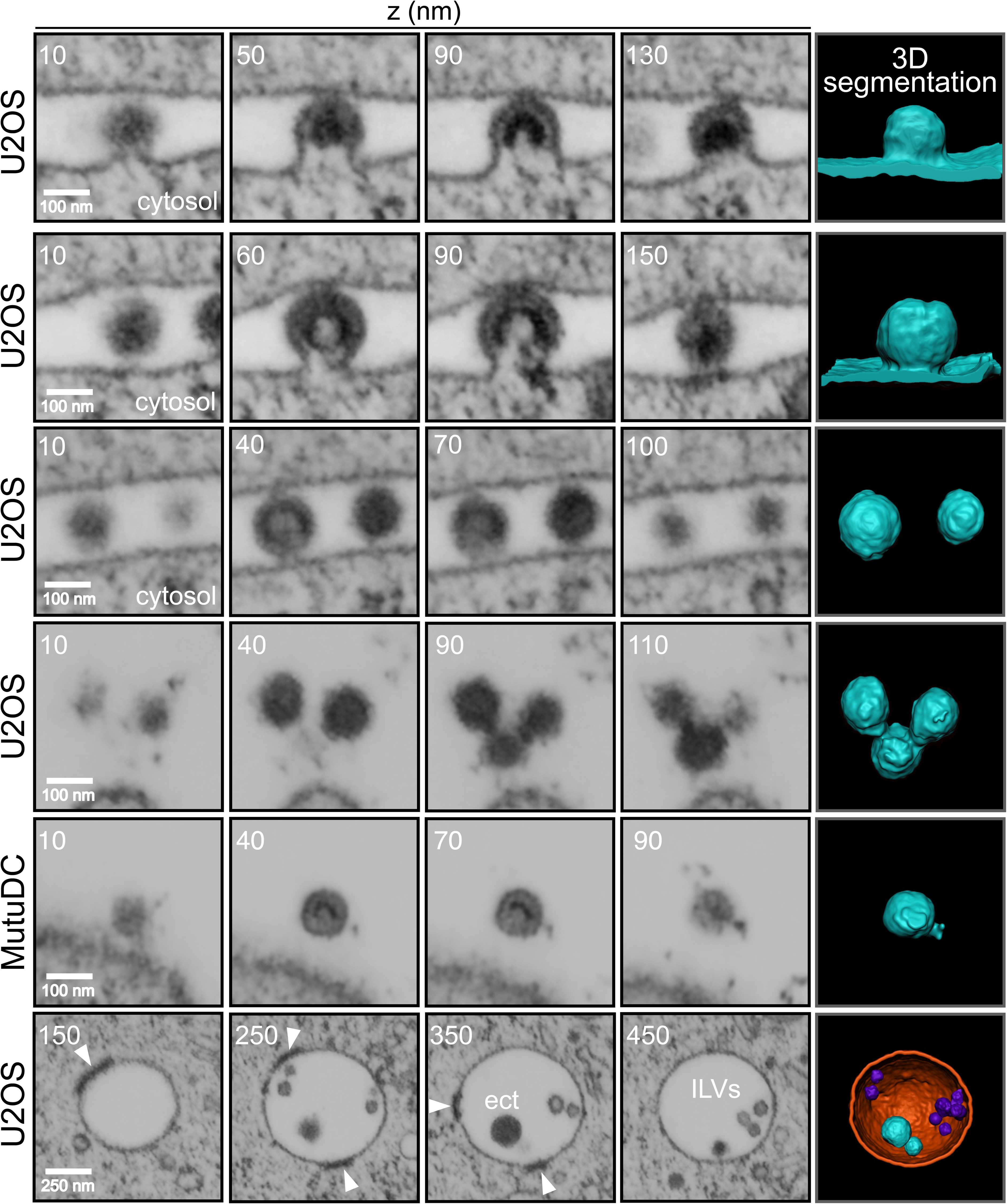
FastFIB reveals ectosomes budding from the plasma membrane and distinguishes ectosome-like vesicles from intraluminal vesicles within endosomes. Representative XY planes at the indicated depths (z, nm) from FIB-SEM volumes of U2OS and MutuDC cells prepared by high-pressure freezing/freeze substitution (HPFS), acquired at 2 × 2 × 1-nm sampling, and processed with FastFIB. The first five rows show ectosomes at different stages of budding from the plasma membrane or as fully released vesicles in the extracellular space between adjacent cells. These vesicles exhibit a characteristic electron-dense layer beneath their limiting membrane that is not resolved in volumes acquired at 5 × 5 × 5-nm sampling. The rightmost panels show the corresponding three-dimensional segmentations (cyan). The bottom row shows sections through a late endosome in a U2OS cell, with electron-dense flat clathrin patches at several locations on its limiting membrane (arrowheads). Its lumen contains two larger vesicles with the morphology of an ectosome and several smaller intraluminal vesicles (ILVs). The corresponding three-dimensional segmentation (right) shows the endosomal limiting membrane (orange), ILVs (purple), and ectosome-like vesicles (light blue). Inspection of the endosomes examined in this study revealed budding profiles matching the size and curvature of the smaller ILVs, but none resembling the larger ectosome-like vesicles, consistent with their internalization rather than formation by budding from the endosomal limiting membrane. Scale bars: 100 nm (first five rows) and 250 nm (bottom row).

### Additional examples of cellular ultrastructure resolved by FastFIB

Additional FastFIB datasets acquired at 2 × 2 × 1-nm sampling illustrate the structural information accessible in complete cellular volumes. The datasets are available for interactive exploration through Neuroglancer in our public repository, with selected reconstructions provided as Supplementary Videos through Zenodo.

One example shows vesicle clusters associated with endoplasmic reticulum exit sites (ERES) (7) distributed throughout the cytoplasm. FastFIB resolves individual transport vesicles within these clusters, distinguishing them from less abundant continuous membrane tubules found elsewhere.

We also examined several complete juxtanuclear Golgi assemblies (available in our public repository and see also Fig. 6). Pioneering serial-section electron tomography by Ladinsky et al. (25) resolved individual cisternae and membrane continuities between adjacent Golgi stacks at approximately 7-nm resolution but examined only part of the Golgi ribbon. Subsequent whole-cell electron tomography reconstructed complete Golgi ribbons at approximately 15–20-nm resolution, providing cellular context but more limited detail of individual cisternal membranes (26). Our FastFIB volumes, acquired at 2 × 2 × 1-nm sampling, combine complete Golgi coverage with fine sampling that permits individual cisternal membranes to be followed throughout the organelle. We observed connections between peripheral regions of adjacent stacks, apparently involving medial or trans cisternae, but found no comparable connections between cis cisternae. Numerous COPI- and clathrin-coated buds and vesicles were also evident, whereas no obvious membrane continuities were detected between cisternae within individual stacks. Our publicly available volumes provide a resource for detailed three-dimensional analysis of Golgi architecture, such as the extent and distribution of cisternae connections between stacks.

**Figure 6.**
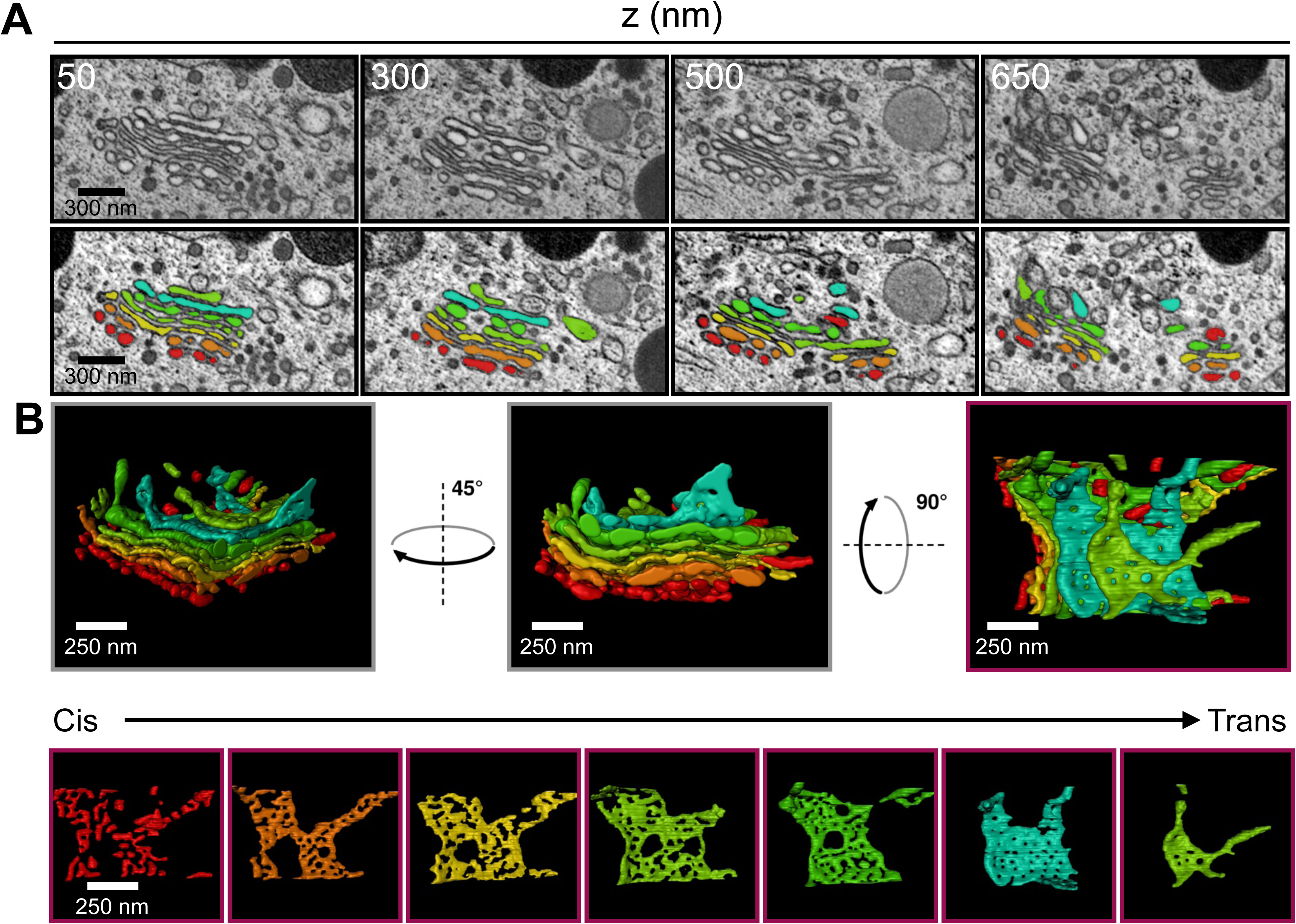
Three-dimensional organization of a Golgi stack resolved by FastFIB. **(A)** Representative XY planes at the indicated depths (50–650 nm) from an FIB-SEM volume of a SUM159 cell acquired at 2 × 2 × 1-nm sampling and processed with FastFIB (acquisition conditions in Table S1). Upper panels show FastFIB-processed images; lower panels show the corresponding images with segmented Golgi cisternae overlaid and color-coded from *cis* (red) to *trans* (cyan/green). Individual cisternae remain distinct, with no detectable membrane continuity between them. Numerous COPI- and clathrin-coated buds and vesicles are also evident, distinguishable by their characteristic electron-dense or bristle-like coats. The complete volume is available for interactive inspection through our online Neuroglancer repository. Scale bars: 300 nm. **(B)** Three-dimensional reconstruction of the segmented Golgi stack shown in **(A)**, viewed from the side (left), after a 45° rotation about the vertical axis (middle), and after a further 90° rotation about the horizontal axis to reveal the cisternae *en face* (right). The lower panels show individual cisternae in *en face* views, ordered from *cis* to trans. Extensive fenestrations are evident throughout the stack. The *cis*-most compartment (red) consists of a discontinuous network of tubules and vesicular profiles rather than a continuous cisternal sheet. Scale bars: 250 nm.

Other examples include mitochondria, in which closely apposed outer and inner membranes remain distinguishable over extended regions, and centrioles at the base of primary cilia, where three-dimensional segmentation reveals the corrugated architecture associated with microtubule triplets. Together, these datasets illustrate how fine sampling preserves ultrastructural detail within complete cellular volumes.

## DISCUSSION

FastFIB changes the practical operating point of volume FIB-SEM by rapidly acquiring low-dose SE and BSE images and recovering the structural information shared by the two detector channels. Under routine conditions, FastFIB increases the effective acquisition rate approximately 30-fold, improving throughput at conventional sampling and making cellular-scale imaging at 2 × 2 × 1-nm sampling practical.

Earlier approaches addressed the acquisition–noise trade-off through improvements in electron optics, detection efficiency, and instrument stability (5) or computational denoising, as in DenoisEM (27). More recently, Chen et al. (28) demonstrated volumetric denoising that exploits correlations between adjacent sections, with FIB-SEM experiments at 5 × 5 × 5-nm sampling principally comparing dwell times of 0.5 and 2 µs. FastFIB instead exploits the largely independent noise in simultaneously acquired SE and BSE images. Its Noise2Noise training principle does not require correlations between adjacent sections and can, in principle, operate on individual planes, although the implemented 3D U-Net also exploits volumetric information. This distinction reduces dependence on learned structural features, which can potentially suppress genuine ultrastructural detail. Indeed, inspection of the published images of Chen et al. (28) suggests that some mitochondrial cristae visible in the raw 5 × 5 × 5-nm images become less distinct after denoising, despite improved overall image contrast. They principally examined a fourfold range of dwell times. Moreover, when we trained and applied their model to our 2 × 2 × 1-nm datasets, the resulting images exhibited pronounced artifacts repeating every five planes along the z-axis. FastFIB, in contrast, preserves recognizable ultrastructural features at 10- to 50-fold shorter dwell times, with partial recovery even at a 100-fold reduction. It requires neither high-dose reference images nor modifications to the microscope or scan pattern and can be fine-tuned on new acquisitions without using synthetic data.

A complementary approach to rapid FIB-SEM was developed by Xu, Hess, and colleagues for large-volume connectomics (5, 21, 29). Their enhanced instruments combine high electron-beam currents, improved electron collection, and extensive modifications for sustained automated acquisition, enabling imaging at approximately 8-nm sampling with dwell times of 0.25–0.5 µs. Increasing beam current, however, enlarges the effective electron probe, imposing a trade-off between spatial resolution and acquisition rate. Xu et al. (5) measured a 50%-edge-rise resolution of 5.5 nm at 4 nA and 2.7 nm at 0.08 nA. Under these conditions, a twofold improvement in spatial resolution requires eightfold more voxels and, to maintain the same electron count per voxel, a 50-fold increase in dwell time. Together, these requirements would reduce the volumetric acquisition rate by a factor of 400.

FastFIB addresses this constraint by accepting lower electron counts per voxel and recovering structural information computationally from paired SE and BSE measurements, without modifying the microscope. At 8 × 8 × 8- or 5 × 5 × 5-nm sampling, FastFIB routinely increases the effective acquisition rate approximately 30-fold. A cellular volume requiring 2–3 days of conventional acquisition at 5 × 5 × 5-nm sampling can therefore be acquired in approximately 2 hours, excluding specimen preparation and instrument setup. The same gain permits acquisition of a correspondingly larger volume in the available microscope time. The advantage is particularly important at finer sampling: moving from 5 × 5 × 5 to 2 × 2 × 1 nm increases the number of voxels per unit volume by 31.25-fold, an increase largely offset by FastFIB. Thus, FastFIB complements enhanced connectomics instruments by making finer cellular-scale sampling practical on conventional microscopes. The approximately 30-fold gain reported here is relative to conventional acquisition on our instrument, not to these already optimized systems.

The principal gain from finer sampling is the ability to capture structural information poorly represented at conventional sampling, rather than simply improving image appearance. Voxel sampling does not itself define spatial resolution, and interpolation of 2 × 2 × 1-nm data onto a 1 × 1 × 1-nm grid adds no information. Finer acquisition sampling nevertheless represents structural boundaries across more voxels, providing additional information for computational denoising. The median 37–63% edge-transition distance decreased from 4.49 nm at 5 × 5 × 5-nm sampling to 3.43 nm at 2 × 2 × 1-nm sampling and to 2.05 nm after deblurring (Fig. S1). Xu et al. (5) reported mean distances of 2.5 nm in xy and 3.1 nm in z at 4-nm isotropic sampling. Although the measurements differ in the structures sampled and statistical treatment, FastFIB achieves edge sharpness of comparable magnitude despite deliberately low-SNR acquisition. These measurements assess edge sharpness, not physical resolution, particularly after deblurring. More stringent morphological benchmarks include the resolved lumens of microtubules and polygonal facets of clathrin coats, neither of which could be recovered from conventionally sampled volumes by interpolation alone.

Many questions in membrane cell biology concern topology rather than simple object detection: whether two membranes are continuous or merely apposed, whether a profile is a tubule or a sequence of vesicles, and from which membrane a vesicle has budded. Coarse sampling can merge adjacent membranes or aligned vesicles into apparently continuous profiles, whereas individual TEM sections cannot establish their three-dimensional relationships. FastFIB permits membrane boundaries and intervening gaps to be followed throughout finely sampled cellular volumes.

The endosomal clathrin lattices illustrate the value of combining nanoscale structural detail with cellular context. Earlier immuno-EM studies established that HRS recruits clathrin to flat domains on early endosomes, where they concentrate ubiquitinated cargo destined for degradation (15, 16, 18, 30). Their structural relationship to intraluminal vesicle (ILV) formation, however, remained uncertain. Sachse et al. (18) found that clathrin coats were absent from inward-budding profiles, whereas three-dimensional reconstructions by Murk et al. (19) placed several buds near coated-domain edges, suggesting a spatial association between cargo sorting and ILV budding. Wenzel et al. (31) subsequently reported repeated waves of ESCRT and clathrin recruitment during ILV formation, supporting a functional relationship without requiring persistent association with the mature bud.

FastFIB resolves these flat domains as extended, predominantly hexagonal clathrin lattices. Hakala et al. (20) independently identified a flat hexagonal clathrin layer on HRS-positive endosomes by correlative cryo-ET and subtomogram averaging. Although cryo-ET provides greater molecular detail, its observations are confined to selected regions within thin cryo-FIB lamellae. FastFIB complements this approach by revealing complete lattices on intact endosomes and their spatial relationship to budding profiles across larger cellular volumes.

None of the 25 ILV buds examined arose beneath a clathrin lattice, and only two were within 25 nm of a lattice edge. Such proximity could permit an interaction mediated by a clathrin triskelion extending beyond the lattice boundary: although a clathrin leg is approximately 50 nm long, its bends at the proximal–distal and distal–terminal domain junctions reduce its effective lateral reach. Nevertheless, most budding profiles were substantially farther from the nearest lattice, and additional buds occurred on endosomes without detectable clathrin patches. These observations argue against a requirement for persistent spatial coupling between assembled clathrin lattices and ILV budding sites. They do not exclude an earlier role for HRS–clathrin domains in cargo sorting or ESCRT recruitment, potentially involving individual clathrin triskelia rather than extended lattices. The distinction emerges from examining numerous intact endosomes rather than selected budding profiles alone.

The ectosome observations illustrate the importance of examining membrane budding within complete cellular volumes. Published ultrastructural studies of ectosome formation are relatively limited and have relied predominantly on conventional TEM, documenting considerable variation in vesicle morphology and diameter, often several hundred nanometers. For example, FIB-SEM tomography revealed extracellular vesicles budding from dermal telocytes with a mean diameter of ∼440 nm (32), whereas TEM and electron tomography identified smaller ectosomes with a mean diameter of ∼130 nm in cultured cardiac telocytes (33). Our observations extend these studies by resolving extracellular ectosomes with a mean diameter of 122 nm and directly comparing their morphology with ectosome-like vesicles (mean diameter, ∼110 nm) and smaller intraluminal vesicles (ILVs; mean diameter, ∼58 nm) within intact endosomes.

The two populations differed not only in size but also in membrane-associated staining and budding curvature. Ectosomes displayed a distinctive electron-dense layer beneath their limiting membrane, absent from the smaller ILVs. Moreover, budding profiles at the plasma membrane matched the larger ectosomes, whereas those at endosomal membranes matched the smaller ILVs. We found no evidence for ectosome-like budding from endosomal membranes. These observations favor plasma membrane budding as the origin of the larger vesicles and suggest that morphologically similar vesicles within endosomes had been internalized. Their morphology is consistent with internalization of plasma membrane-derived ectosomes, although establishing their trafficking route will require molecular labeling or direct tracking.

Our Golgi observations illustrate the value of examining complete organelles at fine voxel sampling. Pioneering electron tomography documented membrane connections between adjacent Golgi stacks, although these studies covered limited portions of the Golgi ribbon (10, 12). More recently, whole-cell FIB-SEM at 4-nm isotropic sampling enabled reconstruction of complete Golgi assemblies. Xu and collaborators (21) resolved fenestrations and tubular extensions within individual cisternae, whereas Müller and colleagues (34) reconstructed Golgi assemblies in pancreatic β cells, focusing on their spatial relationships with microtubules rather than cisternal connectivity.

FastFIB extends these studies by making acquisition of multiple complete juxtanuclear Golgi assemblies at 2 × 2 × 1-nm sampling practical. We observed membrane continuities between peripheral regions of adjacent stacks, apparently linking cisternae at corresponding medial or trans levels, but found no comparable connections between cis cisternae. Nor did we detect obvious membrane continuities between cisternae within individual stacks, despite numerous COPI- and clathrin-coated buds and vesicles. The complete volumes, publicly available for detailed segmentation and further analysis, provide a resource for establishing the topology and distribution of these connections throughout the Golgi ribbon.

Our previously published analysis of ER exit sites (ERES) (7) illustrates a similar sampling-dependent ambiguity between continuity and apposition. We showed that mammalian ERES frequently contain clusters of approximately 5–40 vesicles adjacent to flattened ER domains. While genuine tubules, varicosities, and mixed architectures also occurred, the finely sampled FastFIB volumes resolved individual vesicles within assemblies that could appear tubular at coarser sampling. Thus, at least some profiles previously classified as tubular ERES represent concatenated or closely apposed transport vesicles rather than continuous membrane extensions (7). Subsequent in situ cryo-ET by Downes et al. (9) independently confirmed the central conclusion of our study by directly resolving COPII- and COPI-coated vesicles and buds at unperturbed human ERES. Cryo-ET establishes coat architecture at molecular resolution, but samples selected thin lamellae, where ERES required correlative targeting. In contrast, volume FIB-SEM reveals their abundance, diversity, and distribution throughout cells. Together, these approaches establish molecular identity at selected sites and the widespread vesicular organization of mammalian ERES.

FastFIB has corresponding limitations. It recovers information shared by simultaneously acquired SE and BSE images; it cannot restore a structure absent from the measurements or compensate for inadequate acquisition sampling. Features represented primarily in one detector channel may also be attenuated. Dataset-specific fine-tuning reduces the distribution shift between training and inference but does not eliminate the possibility of reconstruction artifacts. Deblurring sharpens transitions but does not create independent spatial information and must therefore be judged against raw data and structures of known geometry. Finally, volume EM provides static morphology that establishes spatial relationships and membrane continuity but not the temporal sequence of budding, transport, or transient membrane contacts.

Within these limits, FastFIB narrows an important gap between cryo-ET and conventional volume EM. Cryo-ET resolves molecular assemblies within selected thin cellular regions, whereas conventional FIB-SEM preserves cellular context but generally lacks the sampling needed to resolve fine structural details and membrane topology unambiguously. FastFIB combines the large-volume advantage of FIB-SEM with finer spatial sampling, making it possible to examine nanoscale structures within complete cellular volumes. FastFIB thus provides not only faster volume imaging but also a practical means to examine nanoscale architecture in the context of intact cells.

## MATERIALS AND METHODS

### FIB-SEM datasets, specimen preparation, image acquisition, and annotation

We acquired FIB-SEM datasets from four human astroglial SVG-A cells (SVGA-1, SVGA -2, SVGA-3 and SVGA-4), a SUM159 cell, three human induced pluripotent stem cells (35), a U2OS cell knockout in both alleles of G3BP1/2 (U2OS-1) (23) and two cells from a murine derived dendritic-cell line (MutuDC) (24). We also used previously acquired HeLa (3) and SVGA (7) FIB-SEM datasets. Table S1 gives the origin, specimen preparation, acquisition parameters, native volume dimensions, and use of each dataset.

We preserved all specimens by high-pressure freezing, freeze substitution, and epoxy-resin embedding, following procedures described previously (4, 7). The frozen specimens were transferred under liquid nitrogen to substitution medium containing 2% OsO₄, 0.1% uranyl acetate, and 3% water in acetone. Freeze substitution was performed in an EM AFS2 instrument (Leica Microsystems) by warming from −140 to −90°C during 2 h, holding at −90°C for 24 h, warming from −90 to 0°C during 12 h, and then from 0 to 22°C during 1 h. Samples were rinsed three times with anhydrous acetone and three times with propylene oxide, infiltrated three times with 50% Embed 812 resin in propylene oxide, transferred to 100% resin overnight, and desiccated twice in fresh resin for a total of 2 h before polymerization at 65°C for 48 h.

Polymerized blocks were mounted on aluminum pin stubs with conductive silver epoxy, coated with either a 20-nm layer of carbon or a 10-nm layer of platinum, and loaded into a Zeiss Crossbeam 540 FIB-SEM. After eucentric alignment, the stage was tilted to 54° at a working distance of 5 mm to bring the ion and electron beams into coincidence. We located the target from the top surface of the sample by SEM, deposited a protective platinum layer with the gas-injection system, milled a coarse trench with a 30-kV/30-nA gallium ion beam, and polished the exposed block face at 30 kV/7 nA. Registration marks were patterned in the platinum layer with a 1.5-kV/50-pA gallium ion beam, contrast-enhanced by irradiation with a 1.5-kV/5-nA electron beam, and covered with a second platinum layer, as described previously (4, 7).

Serial acquisition alternated gallium-ion milling with SEM imaging of each newly exposed surface. For 8 × 8 × 8-nm sampling, we milled at 8-nm intervals with a 30-kV/3-nA gallium ion beam and acquired images with a lateral pixel size of 8 nm at 1.5 kV and 400 pA. For 5 × 5 × 5-nm sampling, we milled at 5-nm intervals with a 30-kV/3-nA gallium ion beam and acquired images with a lateral pixel size of 5 nm at 1.5 kV and 400 pA. For 2 × 2 × 1-nm sampling, we milled at 1-nm intervals with a 30-kV gallium ion beam and acquired images with a lateral pixel size of 2 nm at 1.5 kV and 800 pA; the ion-beam current used for each dataset is given in Table S2. These dimensions denote voxel sampling, not independently measured spatial resolution. Secondary-electron (SE) and backscattered-electron (BSE) images were acquired simultaneously with the Zeiss InLens and EsB detectors, respectively. Pixel dwell times were 10, 1, 0.5, 0.2, or 0.1 μs, as specified for each dataset in Table S2 and the corresponding figure legends. Within each dwell-time comparison, we held the electron-beam current constant.

We used the 8 × 8 × 8-nm datasets for the initial qualitative comparison of conventional 10-μs acquisition with rapid 0.2-μs acquisition after FastFIB denoising. We used the 5 × 5 × 5-nm datasets for more systematic benchmarking of acquisition rate and image quality and to quantify structures that could be identified reliably at this sampling, including clathrin patches and intraluminal-vesicle (ILV) budding profiles. We used the 2 × 2 × 1-nm datasets to develop and validate FastFIB and to analyze features that required finer sampling, including microtubule lumens, clathrin-lattice organization, and Golgi membrane topology. The range of specimens tested FastFIB across differences in cellular organization and staining.

When indicated, ASEM predictions served only to locate candidate structures or regions of interest. We inspected every object included in a quantitative analysis through its complete three-dimensional extent. We corrected or excluded incomplete and erroneous predictions; ASEM output did not by itself define the final object set. Dataset-specific annotation procedures, object definitions, selection criteria, and measurement methods are described in the corresponding subsections below.

### Underlying principle for FastFIB

Conventional volume FIB-SEM commonly uses 8 × 8 × 8- or approximately 5 × 5 × 5-nm voxel sampling. Specimens preserved by HP-FS are stained principally with osmium and uranium compounds, which associate with membranes and other cellular constituents and generate strong backscattered-electron contrast. Pixel dwell times of approximately 10–20 µs provide sufficient electron counts per voxel to yield high-SNR images suitable for structural interpretation and segmentation.

Changing from 5 × 5 × 5- to 2 × 2 × 1-nm sampling increases the number of voxels per unit volume by a factor of 31.25. A representative 300-µm³ cellular volume contains approximately 2.4 × 10⁹ voxels at 5 × 5 × 5-nm sampling and 7.5 × 10¹⁰ voxels at 2 × 2 × 1-nm sampling. At a dwell time of 10 µs per voxel, the electron-beam dwell time required to image these volumes would increase from approximately 6.7 h to 8.7 d. These estimates exclude ion-beam milling, scan flyback, detector synchronization, and other acquisition overhead.

Maintaining the same electron count, and hence approximately the same signal-to-noise ratio (SNR), in each voxel at the finer sampling would increase both acquisition time and cumulative electron exposure per unit volume by approximately 31-fold. One could, in principle, offset the increase in acquisition time by increasing the electron-beam current in inverse proportion to the reduction in dwell time. Finite source brightness and electron-optical constraints, however, limit the available current; increasing current can enlarge the probe and compromise spatial resolution. Moreover, maintaining the same electron count across 31-fold more voxels preserves the corresponding increase in cumulative electron exposure, with an increased risk of charging, deformation, and other beam-induced damage. We therefore shortened the pixel dwell time without a proportional increase in beam current. This strategy reduced the electron dose and SNR per voxel while permitting densely sampled cellular volumes to be acquired within practical time frames.

FastFIB recovered structural information from these low-SNR data by exploiting the parallel detector architecture of the Zeiss Crossbeam FIB-SEM. Under our imaging conditions, the InLens detector provided secondary-electron (SE) contrast, whereas the energy-selective backscattered-electron (EsB) detector provided backscattered-electron (BSE) contrast, primarily reflecting the distribution of heavy-metal stain. Although both detectors are mounted within the electron column, they collect different electron populations. Because the two signals were recorded simultaneously at each raster position, they depicted the same exposed surface without requiring an additional electron-beam exposure. Their contrast differed, but their structural information was strongly correlated, whereas much of the shot and detector noise in the two channels was independent.

We used the registered, simultaneously acquired low-SNR SE and BSE volumes as paired observations to train a three-dimensional U-Net in a self-supervised Noise2Noise framework. The SE volumes served as inputs and the corresponding BSE volumes as training targets. The network learned the structural relationship between the two channels without requiring high-dose reference images, while suppressing stochastic fluctuations not shared between them. After training, FastFIB generated restored BSE-like volumes from SE data acquired at short dwell times. FastFIB thus combined short-dwell acquisition with computational restoration, allowing conventional volumes to be acquired faster or over larger fields while also making substantially finer spatial sampling practical, without modification of the microscope.

### Data preprocessing

#### XY registration

We corrected translational drift between successive milling planes by registering the SE volume in the XY plane. The first plane defined the global reference frame and received no translation. For each subsequent plane, *n*, we first transformed plane *n* − 1 by its cumulative translation into the global reference frame. This corrected plane served as the local reference for plane *n*, and the cumulative translation assigned to plane *n* − 1 provided the initial estimate for the new search. The displacement measured for plane *n* then updated its cumulative translation relative to the first plane. After registering the complete SE volume, we applied the same translations to the corresponding BSE planes. We did not register the BSE volume independently, thereby preserving pixel-wise correspondence between the two detector channels.

We estimated each translation by coarse-to-fine template matching at one-eighth and one-quarter of the full image dimensions. At each scale, we removed low-frequency intensity variation by subtracting a Gaussian-blurred copy of each plane (σ = 35 pixels), applied a second Gaussian filter (σ = 1 pixel) to suppress high-frequency noise, and normalized the resulting image by z-scoring. We randomly selected up to 60 patches from the reference plane and rejected patches with an intensity standard deviation below 3, which generally corresponded to background or otherwise uniform regions.

For each retained reference patch, we performed normalized template matching within a square search region in the moving plane. The search region was centered at the reference-patch position displaced by the current cumulative translation estimate. At one-eighth scale, we used 96 × 96-pixel patches and a search radius of 16 pixels in each direction; at one-quarter scale, we used 160 × 160-pixel patches and a search radius of 30 pixels. We implemented template matching with OpenCV (Bradski, 2000). The maximum of each correlation map gave the integer-pixel displacement. We fitted the correlation peak locally with a parabola to obtain a subpixel estimate, converted the displacement to full-resolution pixel units, and used the median x and y displacements across all accepted patches as the translation estimate. The estimate obtained at one-eighth scale initialized and was refined by the calculation at one-quarter scale. We applied the final translations to the full-resolution SE images by bilinear interpolation and applied the identical transformations to the corresponding BSE images.

#### Preparation of paired SE and BSE volumes for FastFIB training and inference

Each FIB-SEM acquisition produced matched secondary-electron (SE) and backscattered-electron (BSE) volumes, recorded simultaneously with the Zeiss InLens and EsB detectors, respectively. SEs arise predominantly from a shallow region near the milled surface and therefore provide surface-sensitive contrast; BSEs arise from a larger interaction volume and provide predominantly composition-sensitive contrast. In our datasets, SE images generally had higher signal-to-noise ratio (SNR) but were more susceptible to charging artifacts. The relative SNR of the two channels varied with specimen staining and acquisition conditions.

We stored each detector channel as an ordered series of 8-bit grayscale TIFF files, one XY plane per file, with file order defining the z axis. The preprocessing pipeline comprised four steps and could be run through a graphical user interface (GUI). First, the GUI automatically masked regions outside the specimen; users could instead generate or modify the mask manually. We inverted the grayscale intensities within the retained region and set masked pixels to 255. Second, for datasets acquired at 2 × 2 × 1-nm sampling, we up sampled each XY plane twofold by bilinear interpolation to produce a 1 × 1 × 1-nm isotropic grid. This resampling facilitated visualization and subsequent computation but did not add spatial information. Third, we registered the SE volume as described above and applied the same plane-specific translations to the paired BSE volume. Fourth, we partitioned the registered volumes into overlapping arrays of 2 × 160 × 160 × 160 voxels (SE and BSE channel × z × y × x). Neighboring blocks overlapped by 96 voxels along each spatial axis, corresponding to a stride of 64 voxels. This geometry retained substantial three-dimensional context within the available GPU memory and reduced boundary artifacts during denoising. We stored the blocks and associated metadata in tar shards of approximately 500 MB and streamed them with WebDataset (36).

For training and inference, we converted voxel intensities to 16-bit floating point (float16) and z-scored each detector channel using the mean and standard deviation calculated from the corresponding full volume. Normalization facilitated stable network optimization. Using full-volume rather than block-specific statistics also maintained a common intensity scale among blocks from the same dataset, thereby reducing visible seams when the predicted blocks were recombined into the final denoised volume. During training, we augmented each paired block by random reflection along each spatial axis, rotation by 0°, 90°, 180°, or 270° in the XY plane, and random cropping to 2 × 128 × 128 × 128 voxels. We applied identical transformations to the paired SE and BSE channels to preserve their voxel-wise correspondence during Noise2Noise training. We assigned eight blocks to each of eight NVIDIA A100 GPUs in a DGX A100 system and trained the network with the PyTorch Distributed Data Parallel framework (37), giving a global batch size of 64 blocks.

### FastFIB model architecture and training

During training, we randomly cropped paired SE and BSE blocks to 128 × 128 × 128 voxels. The SE crop served as input to a 13-million-parameter three-dimensional U-Net, and the corresponding BSE crop served as the training target (Fig. 1; (38)). The network had one input and one output channel and four resolution levels containing 32, 64, 128, and 256 feature channels, separated by three downsampling operations. We used GELU activations (39) and Layer Normalization (40). We conditioned intermediate feature maps by feature-wise linear modulation (FiLM) (41), using the mean and standard deviation of the complete, unnormalized SE volume from which each crop originated. Together with per-volume z-score normalization, this conditioning retained information about acquisition-dependent intensity distributions and promoted consistent predictions among crops from the same FIB-SEM dataset. FastFIB operated directly on three-dimensional crops rather than on individual two-dimensional planes, thereby incorporating information from adjacent z planes and improving continuity and denoising across the volume. We also implemented a fully two-dimensional version for applications in which the input data are intrinsically two-dimensional.

We trained the network by minimizing the Charbonnier loss between the predicted BSE crop and the corresponding preprocessed but otherwise unfiltered BSE crop, with α = 0.5 and ε = 1 × 10⁻³ (42). This paired training follows the Noise2Noise principle in that it requires no high-SNR or otherwise clean target image (8, 43). The simultaneously acquired SE and BSE images provide differently contrasted measurements of the same exposed surface, with largely detector-specific stochastic noise. The Gaussian deblurring operation described for the optional deblurring stage was not applied during training of the denoising model.

We optimized the hidden-layer weights with Muon (44) and the input and output convolutional parameters with AdamW (45). We set the AdamW reference learning rate to 1 × 10⁻⁴ for a global batch size of 256 and scaled it linearly to the global batch size of 64 used here, giving a learning rate of 2.5 × 10⁻⁵. The AdamW weight-decay coefficient was 1 × 10⁻⁵. We set the Muon learning rate and weight-decay coefficient to twice and 100 times the corresponding AdamW values, respectively, giving a learning rate of 5 × 10⁻⁵ and a weight-decay coefficient of 1 × 10⁻³. The learning rates increased linearly from zero to their maximum values during the first 1,000 iterations and then decreased to zero according to a cosine schedule. We selected the learning rates and weight-decay coefficients by hyperparameter sweeps. AdamW used β values of 0.9 and 0.999 and ε = 1 × 10⁻⁸; Muon used a Nesterov momentum of 0.95 and five Newton–Schulz iterations. To optimize the three-dimensional convolutional kernels with Muon, we reshaped each hidden-layer weight tensor into a two-dimensional matrix by retaining the output-channel dimension and flattening the input-channel and three spatial dimensions into a single dimension. We restored the original tensor shape after each optimizer update. We used FP16 mixed-precision computation (46) and `torch.compile` (47) to reduce training time and memory use. Training used PyTorch 2.10.0 and CUDA 12.8.

We generated two pretrained FastFIB denoising models. The first operated on volumes acquired at 2 × 2 × 1-nm sampling and resampled onto a 1 × 1 × 1-nm isotropic grid; we trained this model on 25 FIB-SEM datasets (Tables S1 and S2 and our on-line publicly available repository). The second operated on volumes acquired at native 5 × 5 × 5-nm sampling and was trained on 10 different datasets (Tables S1 and S2 and our online publicly available repository). For each model, we reserved two additional datasets for validation and did not use them for parameter optimization. The dimensions of individual training volumes ranged from 236 to 12,440 voxels along their spatial axes for the 1 × 1 × 1-nm model and from 233 to 7,866 voxels for the 5 × 5 × 5-nm model.

We trained each model for 100,000 iterations on eight NVIDIA A100 GPUs, requiring approximately 24 h, and calculated the validation loss every 1,000 iterations. Preliminary training runs showed that the validation loss reached a stable plateau within this interval; we therefore used 100,000 iterations as the fixed endpoint for both models.

### Optional deblurring of finely sampled FastFIB volumes

We applied the optional deblurring stage only to volumes acquired at 2 × 2 × 1-nm sampling and subsequently resampled onto a 1 × 1 × 1-nm isotropic grid. The 1 × 1 × 1-nm grid was an interpolated representation of the 2 × 2 × 1-nm acquisition and did not itself add spatial information. We did not apply this procedure to datasets sampled at 5 × 5 × 5 or 8 × 8 × 8 nm, because their coarser lateral sampling produced unstable training and distorted outputs. After training the FastFIB denoising network, we froze its U-Net encoder and used the resulting multiscale feature maps as input to a separate deblurring decoder (Fig. 1 C.2). During training, we convolved the decoder output with a three-dimensional Gaussian kernel (48) and compared the blurred output with the corresponding raw BSE volume using a Charbonnier loss. Because the loss matched the BSE target to the Gaussian-blurred prediction rather than to the direct decoder output, it encouraged the decoder to generate an output sharper than the BSE target, following the general principle of incorporating a known forward blur operation into self-supervised image restoration (49, 50). During inference, we retained the direct decoder output and omitted the Gaussian convolution.

An initial implementation used a fixed Gaussian width (standard deviation, σ, in voxel units). This approach had two limitations. First, the extent of deblurring had to be specified before training. Second, the loss did not directly constrain high-frequency components of the unblurred decoder output, allowing the network to introduce high-frequency artifacts. A gradient-regularization term reduced these artifacts but also suppressed the intended deblurring. We therefore varied the Gaussian width during training. For each sample at each training step, we selected independent σ values along the x, y, and z axes from a continuous range between zero and a preset maximum. We conditioned the decoder on the selected widths by (FiLM) (41), thereby specifying the extent of deblurring requested for each sample. We also introduced a zero-width consistency loss, defined as the Charbonnier loss between the deblurring-decoder output conditioned on σ = 0 and the output of the frozen FastFIB denoising network. This term constrained the decoder to reproduce the denoised solution when no deblurring was requested and suppressed high-frequency artifacts. Conditioning over a continuous range of nonzero widths then permitted controlled deblurring throughout the specified range.

The deblurring decoder contained half the number of hidden channels used at each level of the denoising decoder, corresponding to approximately 1.6 million trainable parameters. The maximum Gaussian width increased linearly from σ = 0 to σ = 6 voxels during the first 5,000 training iterations and remained at 6 thereafter. We implemented the three-dimensional Gaussian convolution in Fourier space to reduce memory use and improve numerical stability. The zero-width consistency loss had a weight of 0.5. We trained the decoder for 100,000 iterations with a per-GPU batch size of four. All other optimization and training parameters were identical to those used for the FastFIB denoising network.

### Dataset-specific fine-tuning and inference with FastFIB

For each paired SE/BSE dataset not included in the original training set, we fine-tuned the pretrained denoising model for 5,000 iterations using blocks from that dataset. Fine-tuning on the same hardware used for model training required approximately 40 min. When deblurring was required, we subsequently fine-tuned the pretrained deblurring decoder for an additional 5,000 iterations. The implementation permits either fine-tuning period to be shortened to increase throughput or extended when the new dataset differs substantially from the training distribution, for example in voxel sampling or staining. We used AdamW with a base learning rate of 1 × 10⁻⁵ for both steps. The learning rate increased linearly from zero to its base value during the first 250 iterations.

During deblurring fine-tuning, the maximum Gaussian width increased linearly from zero to its selected value during the first 1,000 iterations. We did not perform validation during these dataset-specific fine-tuning runs and assessed output quality by direct visual inspection. The standard 5,000-iteration fine-tuning period was sufficient for all datasets analyzed here; additional iterations remain available for datasets that require further adaptation. For inference with the denoising model, we passed each 160 × 160 × 160-voxel SE block through the complete U-Net. When deblurring was requested, we instead passed the block through the denoising U-Net encoder and the deblurring decoder, conditioned on the specified nonzero Gaussian width. For all deblurred images presented in this study, we used σ = 6 voxels along each spatial axis, the maximum width used during training and fine-tuning. The Gaussian reblurring operation used to define the training loss was omitted during inference, and we retained the direct output of the deblurring decoder.

To exclude boundary artifacts introduced by the convolutional operations, we removed 16 voxels from each face of every predicted block, retaining a central volume of 128 × 128 × 128 voxels. We reassembled the overlapping output blocks by Gaussian-weighted sliding-window blending (51). For each inference batch, we calculated the 0.01 and 0.98 quantiles of the predicted intensities. The smallest 0.01 quantile and the largest 0.98 quantile across all batches defined a single clipping and linear-normalization range for the complete reconstructed volume. We clipped intensities to this range, mapped the retained values linearly to 0–255, and converted them to unsigned 8-bit integers. We stored intermediate arrays as memory-mapped files and exported the final volume as an ordered series of two-dimensional TIFF images, one XY plane per file, matching the organization and data type of the raw FIB-SEM data.

### Edge-transition distance estimation

We measured 37–63% two-dimensional edge-transition distances in FastFIB-denoised data using a Python port of the method described by (6) and previously applied to FIB-SEM data by (5). The port preserved the original algorithm and default parameters, with added batch processing and parallel execution to accelerate analysis of complete datasets. The algorithm first identified candidate edge centers from the local gradient magnitude (Fig. S1A). For each candidate, it determined the transition direction from the local image gradients and extracted a 25-pixel intensity profile along that direction using interpolation. The minimum and maximum intensities, each averaged over a four-pixel neighborhood, defined the 0–100% intensity transition, from which the 37–63% transition distance was calculated. We collected measurements from all detected edges across all XY planes of a volume and used the median of the resulting distribution as the representative 37–63% edge-transition distance.

We applied the analysis to XY planes from volumes acquired at native 5 × 5 × 5-nm sampling, volumes acquired at 2 × 2 × 1-nm sampling and resampled onto a 1 × 1 × 1-nm grid, and the corresponding deblurred volumes (Fig. S1A). Figure S1B shows the distributions of measured edge-transition distances, with median values indicated by vertical dashed lines. The median distances were 4.49, 3.43, and 2.05 nm, respectively. We report medians rather than means because the distributions were heavy-tailed.

To account for possible anisotropy or distortion along the z axis, we extended the analysis to three dimensions. From each experimental volume, we selected 300 random subvolumes of 192 × 192 × 192 voxels and restricted edge localization and measurement to the central 128 × 128 × 128-voxel region. We generalized the two-dimensional edge-localization, profile-extraction, and transition-measurement procedures to three dimensions. The resulting distributions are shown in Fig. S1C. Median three-dimensional edge-transition distances were 4.24 nm for volumes acquired at 5 × 5 × 5-nm sampling, 3.28 nm for volumes acquired at 2 × 2 × 1-nm sampling and resampled to 1 × 1 × 1 nm, and 1.94 nm for the corresponding deblurred volumes.

### Computational requirements and performance

We performed all model training and inference on a DGX A100 system equipped with eight NVIDIA A100 Tensor Core GPUs. To assess portability, we also ran the same pipelines on two representative systems: a professional workstation equipped with four NVIDIA RTX 6000 GPUs and a laptop equipped with a single NVIDIA RTX 3070 Ti GPU. Table S3 summarizes the hardware configurations and benchmark results. All training and inference procedures ran successfully on all three systems, with throughput varying according to the available computational resources.

We processed volumes block-wise and used memory-mapped arrays during inference, thereby avoiding the need to retain the complete input or reconstructed volume in system memory. This implementation allowed datasets larger than the available RAM or GPU memory to be processed without changing the trained model or the dimensions of the individual inference blocks. As a representative benchmark, we performed inference on a volume of 700 × 2,437 × 7,862 voxels (z × y × x). Standard denoising required approximately 6 min on the DGX A100 system, 9 min on the professional workstation, and 50 min on the laptop. Inference with the deblurring model required approximately 7, 12, and 100 min, respectively.

## Supporting information

Movie S1, related to Figure 3 - Endosome CP1

Movie S2, related to Figure 3 - Endosome HM CP1

Movie S3, related to Figure 3 - Endosome HM ILV

Movie S4, related to Figure 3 - Endosome ILV 2

Movie S5, related to Figure 4 - Clathrin coat FF 1

Movie S6, related to Figure 4 - Microtubule 1

Movie S7, related to Figure 5 - Ectocytosis 1

Movie S8, related to Figure 5 - Ectocytosis 2

Movie S9, related to Figure 5 - Ectosome 1

Movie S10, related to Figure 5 - Ectosome 2

Movie S11, related to Figure 5 - Endosome 1

Movie S12, related to Figure 6 - SUM159 Golgi 1

## ACKNOWLEDGMENTS

We thank A. Sanyal for assistance with FIB-SEM sample preparation; J. O’Connor for establishing and maintaining the computing infrastructure; Akhil Nair and Athul Nair for assistance with the analysis of spatial relationships between endosomal clathrin patches, intraluminal vesicles, and budding profiles; and members of our laboratory for helpful discussions. We thank the Andersen laboratory for providing G3BP1/2-knockout U2OS cells and Hidde Ploegh for providing murine dendritic cells (MutuDC).

## AUTHOR CONTRIBUTIONS

T. Kirchhausen, J. I. Costa-Filho, and E. Somerville conceived and designed the study. E. Somerville maintained the FIB-SEM instrument and performed sample imaging and data preprocessing. J. I. Costa-Filho developed and implemented the FastFIB computational pipeline, organized the public data repository, and developed the online tools for three-dimensional data visualization. T. Kirchhausen wrote the manuscript with input from all authors. All authors reviewed and approved the final manuscript.

## AI USE DISCLOSURE

We used ChatGPT (OpenAI) to assist with language editing and manuscript preparation, and ChatGPT and Codex (OpenAI) to assist with the development of FastFIB software. The authors reviewed and validated the resulting code and analyses and take full responsibility for the scientific content, computational methods, and conclusions of this work.

## DATA AVAILABILITY

The complete FIB-SEM datasets subjected to FastFIB (880 GB) are available for interactive three-dimensional exploration through the Kirchhausen Laboratory Data Explorer https://kirchhausenlab.github.io/tklab_data_explorer/. The Neuroglancer-based viewer accesses compressed, multiresolution representations optimized for rapid visualization, without requiring users to download the original image volumes, which remain stored on the server. Movies illustrating selected three-dimensional reconstructions and segmentations are available through Zenodo https://zenodo.org/uploads/24668234. Because of the large size of the original FIB-SEM datasets (5.2TB for training and 880GB for the images processed for FastFIB), direct public download is not provided. The original image files are available from the corresponding author upon reasonable request.

## CODE AVAILABILITY

The FastFIB computational pipeline, including training, optional fine-tuning, denoising, deblurring, and inference procedures, together with a graphical user interface (GUI) that enables users to train and apply FastFIB to their own FIB-SEM datasets, will be publicly available through the Kirchhausen Laboratory GitHub repository https://kirchhausenlab.github.io/fastfib/. The GUI provides access to instructions for the training and processing workflows that can be used with data acquired by the users without requiring that they interact directly with the underlying code.

