## Supplementary Figures S1-S3, Tables S1-S3 and Legends for "FastFIB: Self-Supervised Denoising Accelerates Volume FIB-SEM and Enables Finer Spatial Sampling"

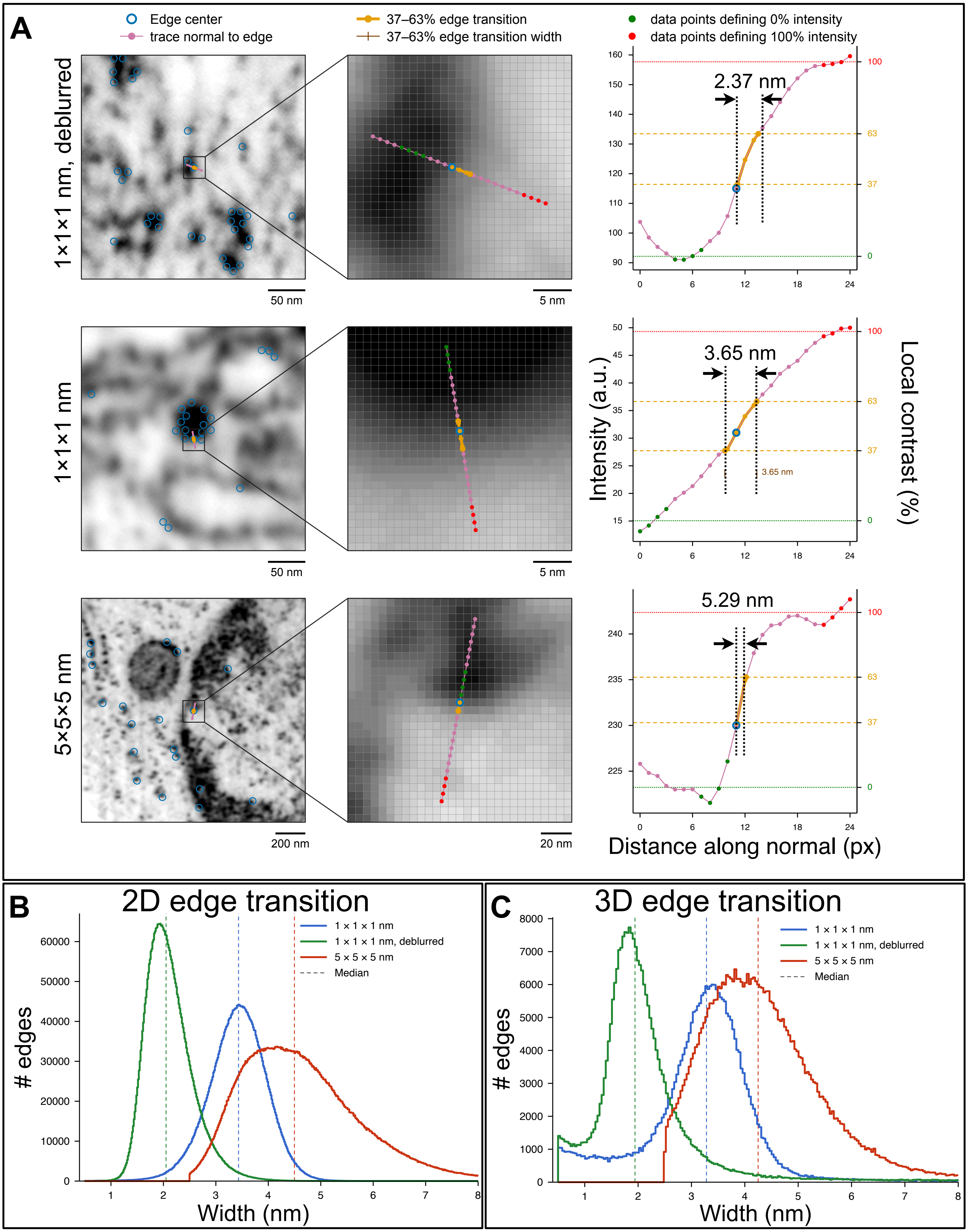

A
Edge center
trace normal to edge
37–63% edge transition
37–63% edge transition width
data points defining 0% intensity
data points defining 100% intensity
1×1×1 nm, deblurred
50 nm
5 nm
2.37 nm
160
150
140
130
120
110
100
90
0
6
12
18
24
100
63
37
0
1×1×1 nm
50 nm
5 nm
Intensity (a.u.)
3.65 nm
3.65 nm
50
45
40
35
30
25
20
15
0
6
12
18
24
100
63
37
0
Local contrast (%)
5×5×5 nm
200 nm
20 nm
5.29 nm
240
235
230
225
0
6
12
18
24
100
63
37
0
Distance along normal (px)
B
2D edge transition
1 × 1 × 1 nm
1 × 1 × 1 nm, deblurred
5 × 5 × 5 nm
Median
### edges
60000
50000
40000
30000
20000
10000
0
1
2
3
4
5
6
7
8
Width (nm)
C
3D edge transition
1 × 1 × 1 nm
1 × 1 × 1 nm, deblurred
5 × 5 × 5 nm
Median
### edges
8000
7000
6000
5000
4000
3000
2000
1000
0
1
2
3
4
5
6
7
8
Width (nm)


**Figure S1**

**Figure S1. Edge-transition analysis of FastFIB-processed volumes.**

**(A)** Examples of 37–63% edge-transition measurements in individual XY planes from volumes of an SVG-A cell, prepared by HPFS and imaged by FIB-SEM acquired at 2 × 2 × 1-nm sampling, resampled onto a 1 × 1 × 1-nm grid, and deblurred (top) or denoised only (middle), and from a volume acquired at 5 × 5 × 5-nm sampling and denoised (bottom). Edge centers (blue circles) were detected in each plane (left column). A 25-pixel intensity profile was sampled normal to each edge (magenta lines); only the profile for a selected edge is shown. The boxed region surrounding this edge is enlarged in the middle column, with pixel boundaries indicated. The right column shows the corresponding intensity profile (left axis), interpolated to 25 equally spaced positions along the edge normal. Green and red points indicate the samples used to define the local 0% and 100% intensity levels, respectively (right axis). Orange points mark the 37% and 63% levels used to measure the edge-transition distance. Dotted lines indicate the 0% and 100% levels; dashed lines indicate the 37% and 63% levels. Brown bars show the measured edge-transition distances (2.37, 3.65, and 5.29 nm). Pixel sizes are 1 nm (top and middle) and 5 nm (bottom). Scale bars: 50 nm (top and middle) and 200 nm (bottom) in the left panels; 5 nm (top and middle) and 20 nm (bottom) in the middle panels.

**(B)** Distributions of two-dimensional 37–63% edge-transition distances measured across all XY planes of volumes acquired at 5 × 5 × 5-nm sampling and denoised (red), acquired at 2 × 2 × 1-nm sampling, resampled onto a 1 × 1 × 1-nm grid, and denoised (blue), or additionally deblurred (green). Dashed lines indicate the corresponding median distances of 4.49, 3.43, and 2.05 nm.

**(C)** Three-dimensional edge-transition analysis of the same volumes. Measurements were obtained from 300 randomly selected sub volumes of 192 × 192 × 192 voxels per volume, restricting edge detection to the central 128 × 128 × 128-voxel.

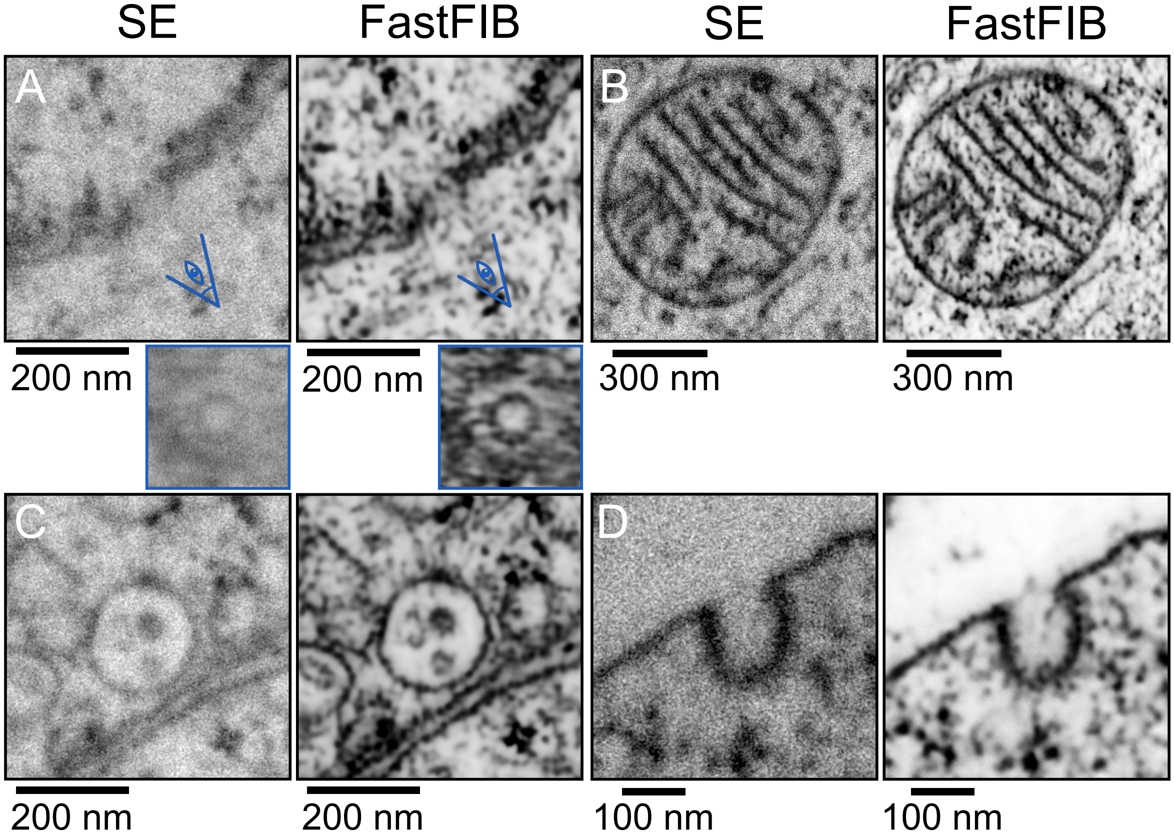

SE
FastFIB
SE
FastFIB
A
200 nm
200 nm
B
300 nm
300 nm
C
200 nm
200 nm
D
100 nm
100 nm


**Figure S2**

**Figure S2. FastFIB denoising of subcellular structures imaged at 2 × 2 × 1-nm sampling. Related to Fig. 3.**

Representative planes from FIB–SEM volumes acquired at 2 × 2 × 1-nm sampling and interpolated onto a 1 × 1 × 1-nm grid. Panels compare the original SE images used as FastFIB input with the corresponding FastFIB-processed images.

**(A)** Cross-section of the double-membrane nuclear envelope interrupted by a nuclear pore. The insets are orthogonal reslices of the volume en face to the pore. The eye symbol shows the viewing direction for that reslice. **(B)** Cross-section of a mitochondrion showing its membrane boundary and cristae.

**(C)** Cross-section of an endosome showing its limiting membrane, a short electron-dense segment corresponding to a flat clathrin patch on its cytosolic face, and several adjacent intraluminal vesicles (ILVs).

**(D)** Cross-section of an endocytic clathrin-coated pit at the plasma membrane. The FastFIB-processed image reveals the characteristic bristle-like appearance of the clathrin coat, as observed in conventional thin-section TEM.

Scale bars: 100 nm (D), 200 nm (A and C), and 300 nm (B). Insets in A are shown at the same magnification as the main panels

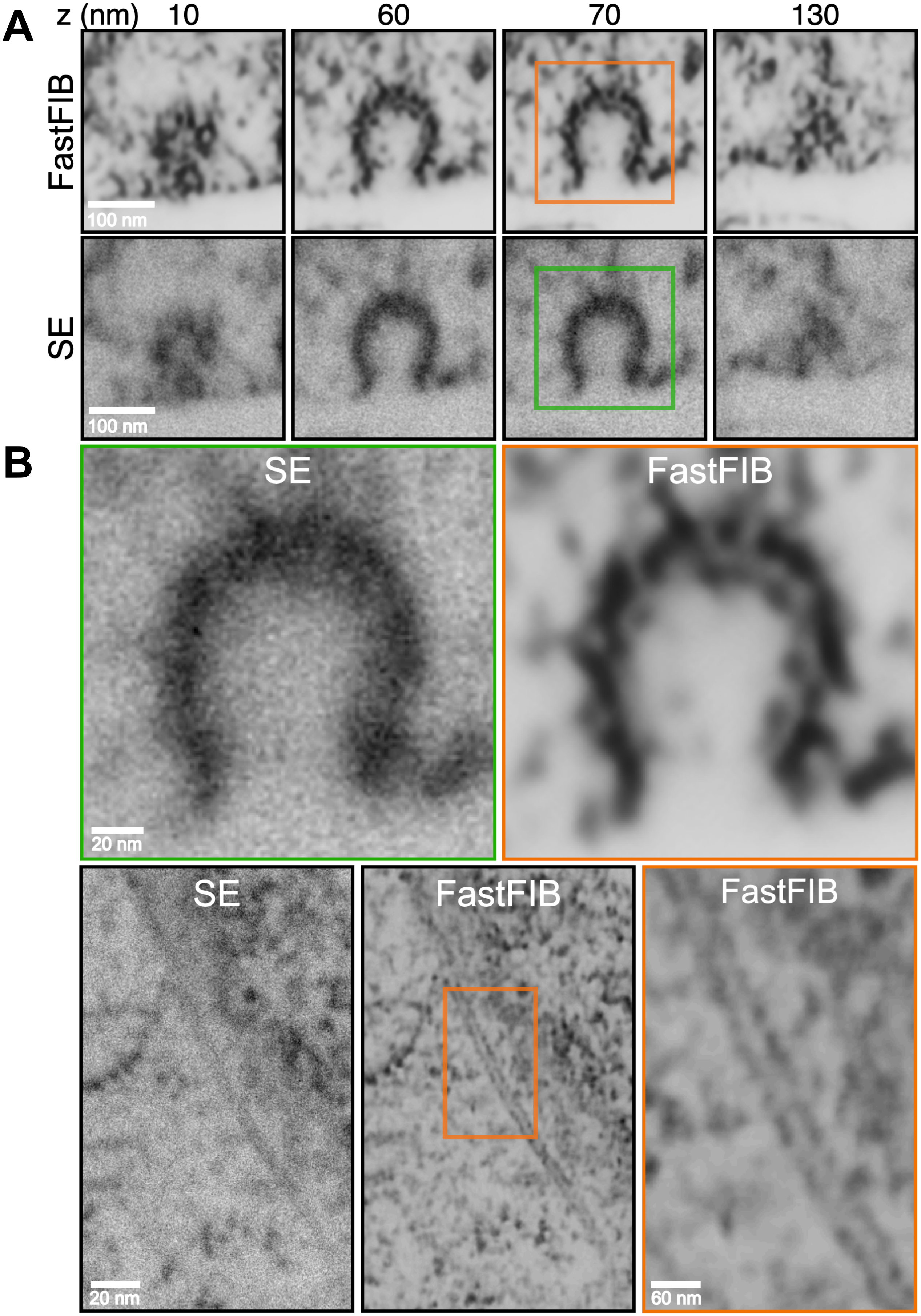

A
z (nm) 10 60 70 130
FastFIB
100 nm
SE
100 nm
B
SE
20 nm
FastFIB
SE
20 nm
FastFIB
FastFIB
60 nm


Figure S3

**Figure S3. Additional examples of ultrastructural detail recovered by FastFIB at 2 × 2 × 1-nm sampling. Related to Fig. 3.**

Representative planes from FIB–SEM volumes acquired at 2 × 2 × 1-nm sampling of SVG-A3 cells prepared by high-pressure freezing/freeze substitution (HPFS), , and processed with FastFIB, as in Fig. 3.

**(A)** Representative XY planes at the indicated depths (10–130 nm) showing an endocytic clathrin-coated pit at the plasma membrane. Upper panels show FastFIB-processed images; lower panels show the corresponding original SE images. Enlarged views of the boxed regions at z = 70 nm compare the original SE image (green) with the FastFIB-processed image (orange), revealing the characteristic bristle-like appearance of the clathrin coat, largely obscured by noise in the original image. Scale bars: 100 nm (upper panels) and 20 nm (enlarged views).

**(B)** Original SE image (left) and corresponding FastFIB-processed image (middle) showing a microtubule viewed longitudinally. The enlarged view of the boxed region (right) highlights the that the microtubule is hollow, which is difficult to distinguish in the original SE image but become apparent after FastFIB processing. Scale bars: 20 and 100 nm.

### Table S1. Biological conditions of FIB–SEM datasets

| | |
|---|---|
| ***SVGA-1*** | |
| *Description:* | SVG-A cells were purchased from ATCC (CRL 8621) and cultured in MEM media (Corning 10-009-CV) supplemented with 10% FBS (Atlanta Biologicals S11150H). Cells were grown in 6 x 0.1-mm sapphire disks (Technotrade 616-100) placed in 24-well plates and cultured overnight at 37°C and 5% $CO_2$ before incubation with AAV2 for 30 minutes followed by high-pressure freezing. |
| *Protocol:* | High-pressure freezing was performed using a Wohlwend Compact 02 instrument |
| *Publication:* | This study |
| *Voxel Size* | 8 × 8 × 8 nm |
| *Data Location:* | https://kirchhausenlab.github.io/tklab_data_explorer/ |
| ***SVGA-2*** | |
| *Description:* | SVG-A cells were purchased from ATCC (CRL 8621) and cultured in MEM media (Corning 10-009-CV) supplemented with 10% FBS (Atlanta Biologicals S11150H) and grown in 6 x 0.1-mm sapphire disks (Technotrade 616-100) placed in 24-well plates and cultured overnight at 37°C and 5% $CO_2$ followed by high-pressure freezing. |
| *Protocol:* | High-pressure freezing was performed using a Wohlwend Compact 02 instrument |
| *Publication:* | This study |
| *Voxel Size* | 5 × 5 × 5 nm |
| *Data Location:* | https://kirchhausenlab.github.io/tklab_data_explorer/ |
| ***SVGA-3*** | |
| *Description:* | SVG-A cells were purchased from ATCC (CRL 8621) and cultured in MEM media (Corning 10-009-CV) supplemented with 10% FBS (Atlanta Biologicals S11150H). Cells were grown in 6 x 0.1-mm sapphire disks (Technotrade 616-100) placed in 24-well plates and cultured overnight at 37°C and 5% $CO_2$ followed by high-pressure freezing. |
| *Protocol:* | High-pressure freezing was performed using a Wohlwend Compact 02 instrument |
| *Publication:* | This study |
| *Voxel Size* | 2 x 2 x 1 nm |
| *Data Location:* | https://kirchhausenlab.github.io/tklab_data_explorer/ |
| ***SVGA-4*** | |
| *Description:* | SVG-A cells were purchased from ATCC (CRL 8621) and cultured in MEM media (Corning 10-009-CV) supplemented with 10% FBS (Atlanta Biologicals S11150H). Cells were grown in 6 x 0.1-mm sapphire disks (Technotrade 616-100) placed in 24-well plates and cultured overnight at 37°C and 5% $CO_2$ followed by high-pressure freezing. |
| *Protocol:* | High-pressure freezing was performed using a Wohlwend Compact 02 instrument |
| *Publication:* | This study |
| *Voxel Size* | 2 x 2 x 1 nm |
| *Data Location:* | https://kirchhausenlab.github.io/tklab_data_explorer/ |
| ***IPSC-1*** | |
| *Description:* | BR33 human iPSCs (provided by Dr. Tracy Young-Pearse; Paull et al., 2015) were maintained in StemFlex medium (Life Technologies A33493) on Growth Factor Reduced Matrigel (Corning 354320). Approximately 200,000 cells were seeded onto GFR Matrigel–coated 6 x 0.1-mm sapphire disks (Technotrade 616-100) placed in 24-well plates and cultured overnight at 37°C and 5% $CO_2$ before high-pressure freezing. |
| *Protocol:* | High-pressure freezing was performed using a Wohlwend Compact 02 instrument |
| *Publication:* | This study |
| *Voxel Size* | 2 x 2 x 1 nm |
| *Data Location:* | https://kirchhausenlab.github.io/tklab_data_explorer/ |
| ***IPSC-2*** | |
| *Description:* | BR33 human iPSCs (provided by Dr. Tracy Young-Pearse; Paull et al., 2015) were maintained in StemFlex medium (Life Technologies A33493) on Growth Factor Reduced Matrigel (Corning 354320). Approximately 200,000 cells were seeded onto GFR Matrigel–coated 6 x 0.1-mm sapphire disks (Technotrade 616-100) placed in 24-well plates and cultured overnight at 37°C and 5% $CO_2$ before high-pressure freezing. |

| | |
|---|---|
| *Protocol:* | High-pressure freezing was performed using a Wohlwend Compact 02 instrument |
| *Publication:* | This study |
| *Voxel Size* | 2 x 2 x 1 nm |
| *Data Location:* | https://kirchhausenlab.github.io/tklab_data_explorer/ |
| ***IPSC-3*** | |
| *Description:* | BR33 human iPSCs (provided by Dr. Tracy Young-Pearse; Paull et al., 2015) were maintained in StemFlex medium (Life Technologies A33493) on Growth Factor Reduced Matrigel (Corning 354320). Approximately 200,000 cells were seeded onto GFR Matrigel–coated 6 x 0.1-mm sapphire disks (Technotrade 616-100) placed in 24-well plates and cultured overnight at 37°C and 5% $CO_2$ before high-pressure freezing. |
| *Protocol:* | High-pressure freezing was performed using a Wohlwend Compact 02 instrument |
| *Publication:* | This study |
| *Voxel Size* | 2 x 2 x 1 nm |
| *Data Location:* | https://kirchhausenlab.github.io/tklab_data_explorer/ |
| ***U2OS-1*** | |
| *Description:* | U2OS G3BP1/2 double-knockout cells (provided by the laboratory of Dr. P. Anderson; Kedersha et al., 2016) were maintained in DMEM (Corning 10-013-CV) supplemented with 10% FBS (Atlanta Biologicals S11150H) and 1% penicillin–streptomycin (Sigma-Aldrich P4333) at 37°C in 5% $CO_2$. Cells were plated on 6 × 0.1-mm sapphire disks (Technotrade 616-100) placed in 24-well plates and cultured overnight at 37°C and 5% $CO_2$ before high-pressure freezing. |
| *Protocol:* | High-pressure freezing was performed using a Wohlwend Compact 02 instrument |
| *Publication:* | This study |
| *Voxel Size* | 2 x 2 x 1 nm |
| *Data Location:* | https://kirchhausenlab.github.io/tklab_data_explorer/ |
| ***MutuDC-1*** | |
| *Description:* | MutuDC1940 murine splenic $CD8α^+$ dendritic cells (provided by the laboratory of Dr. Hidde Ploegh, Boston Children's Hospital) were maintained in HyClone RPMI 1640 medium with HEPES and L-glutamine (Cytiva; VWR 16750-086) supplemented with 8% FBS (Atlanta Biologicals S11150H), 50 μM β-mercaptoethanol, 10 mM HEPES, 2.0 g/L sodium bicarbonate, 1% penicillin–streptomycin (Sigma-Aldrich P4333) at 37°C in 5% $CO_2$. Cells were plated on 6 × 0.1-mm sapphire disks (Technotrade 616-100) placed in 24-well plates and cultured overnight at 37°C and 5% $CO_2$, followed by 2 h treatment with 10 μg/mL LPS (gift from Dr. Jonathan Kagan, Boston Children's Hospital) before high-pressure freezing. |
| *Protocol:* | High-pressure freezing was performed using a Wohlwend Compact 02 instrument |
| *Publication:* | This study |
| *Voxel Size* | 2 x 2 x 1 nm |
| *Data Location:* | https://kirchhausenlab.github.io/tklab_data_explorer/ |
| ***SUM159-1*** | |
| *Description:* | SUM159 human breast carcinoma cells (provided by Dr. J. Brugge) were maintained in complete medium (DMEM/F-12 (Gibco 11320-033) supplemented with 5% FBS (Atlanta Biologicals S11150H), 1% penicillin–streptomycin (Sigma-Aldrich P4333), 1 μg/ml hydrocortisone (Sigma H4001), 5 μg/ml insulin (Sigma I1882) and 10 mM HEPES, pH 7.2 (Cytiva SH30237.01)) at 37°C in 5% $CO_2$. Cells were plated on 6 × 0.1-mm sapphire disks and cultured overnight before high-pressure freezing. |
| *Protocol:* | High-pressure freezing was performed using a Wohlwend Compact 02 instrument |
| *Publication:* | This study |
| *Voxel Size* | 2 x 2 x 1 nm |
| *Data Location:* | https://kirchhausenlab.github.io/tklab_data_explorer/ |

**Table S1. Biological conditions and preparation of FIB–SEM datasets.**

Summary of the cell types and experimental conditions corresponding to the FIB–SEM datasets used in this study. For each dataset, the table provides the cell source, culture and experimental conditions, specimen preparation protocol, voxel sampling, publication status, and data location. Samples were subjected to high-pressure freezing using a Wohlwend Compact 02 instrument followed by freeze substitution, as described in Materials and Methods.

### Table S2. Summary of FIB–SEM datasets used in this study

| Figure Panels | Dataset ID | Voxel sampling (nm) | Dwell time (µs) | Volume ($µm^3$) |
|---|---|---|---|---|
| 2A | **SVGA-1** | 8 × 8 × 8 | 10, 1, 0.2 | 106, 225, 1542 |
| 2B | **SVGA-2** | 5 × 5 × 5 | 10, 1, 0.2 | 308, 166, 143 |
| 3A, 4A | **SVGA-3** | 2 × 2 × 1 | 1 | 69, 58 |
| 2C | **IPSC-1** | 2 × 2 × 1 | 1, 0.5, 0.1 | 7, 12, 10 |
| 3C, 3D | **IPSC-2** | 2 × 2 × 1 | 1 | 45, 45 |
| 4B | **IPSC-3** | 2 × 2 × 1 | 2 | 58 |
| 5 (rows 1-4) | **U2OS-1** | 2 × 2 × 1 | 1 | 135 |
| 5 (row 5) | **MutuDC-1** | 2 × 2 × 1 | 1 | 8 |
| 5 (row 6) | **U2OS-2** | 2 × 2 × 1 | 1 | 135 |
| 6 | **Sum159-1** | 2 × 2 × 1 | 1 | 8 |
| S2A, S2B, S2D | **IPSC-2** | 2 × 2 × 1 | 1 | 45, 50, 45 |
| S2C | **MutuDC-1** | 2 × 2 × 1 | 1 | 58 |
| S3A | **SVGA-3** | 2 × 2 × 1 | 1 | 69 |
| S3B | **IPSC-2** | 2 × 2 × 1 | 2 | 69 |

**Footnotes:** Table indicates the corresponding figure panels, dataset identifiers, voxel sampling, pixel dwell times, and acquired volume dimensions. All datasets were acquired using a ZEISS Crossbeam 540 FIB–SEM controlled by Atlas 3D or Atlas 5 software, with the stage tilted to 54° and a working distance of 5 mm. Images were acquired at an accelerating voltage of 1.5 kV and an electron-beam current of 800 pA using simultaneous secondary-electron (SE; InLens detector) and backscattered-electron (BSE; energy-selective backscattered [EsB] detector with the EsB grid set to 800 V) imaging. FIB milling was performed at 30 kV with currents of 1.5 or 3 nA and milling increments matching the indicated z-sampling. Volume dimensions refer to the original acquired datasets before interpolation. Datasets acquired at 2 × 2 × 1 nm sampling were interpolated onto a 1 × 1 × 1 nm grid before FastFIB processing (see Methods and on-line data repository).


**Table S2. Summary of FIB–SEM datasets used in this study**

Table indicates the corresponding figure panels, dataset identifiers, voxel sampling, pixel dwell times, and acquired volume dimensions. All datasets were acquired using a ZEISS Crossbeam 540 FIB–SEM controlled by Atlas 3D or Atlas 5 software, with the stage tilted to 54° and a working distance of 5 mm. Images were acquired at an accelerating voltage of 1.5 kV and an electron-beam current of 800 pA using simultaneous secondary-electron (SE; InLens detector) and backscattered-electron (BSE; energy-selective backscattered [EsB] detector with the EsB grid set to 800 V) imaging. FIB milling was performed at 30 kV with currents of 1.5 or 3 nA and milling increments matching the indicated z-sampling. Volume dimensions refer to the original acquired datasets before interpolation. Datasets acquired at 2 × 2 × 1 nm sampling were interpolated onto a 1 × 1 × 1 nm grid before FastFIB processing (see Methods and on-line data repository).

### Table S3. Computational requirements and performance of FastFIB on different hardware configurations.

| Workstation | DGX | Professional | Laptop |
| --- | --- | --- | --- |
| **Hardware specifications** | | | |
| GPU | 8 x A100 | 4 x RTX 6000 | 1 x RTX 3070 Ti |
| VRAM, per GPU | 40 GB | 48 GB | 8 GB |
| RAM | 2 TB | 755 GB | 16 GB |
| # of CPU cores | 256 | 32 | 8 |
| **Base training** | | | |
| Batch size, per-GPU (global) | 8 (64) | 8 (32) | 1 (1) |
| Peak VRAM usage, per-GPU | 31 GB | 31 GB | 3 GB |
| **Deblurring training** | | | |
| Batch size, per-GPU (global) | 4 (32) | 4 (16) | 1 (1) |
| Peak VRAM usage, per-GPU | 25 GB | 25 GB | 5 GB |
| **Base inference** | | | |
| Batch size, per-GPU (global) | 8 (64) | 8 (32) | 1 (1) |
| Peak VRAM usage, per-GPU | 23 GB | 23 GB | 4.2 GB |
| Total time, typical volume | 6 min | 9 min | 50 min |
| **Deblurring inference** | | | |
| Batch size, per-GPU (global) | 8 (64) | 8 (32) | 1 (1) |
| Peak VRAM usage, per-GPU | 29 GB | 29 GB | 4.5 GB |
| Total time, typical volume | 7 min | 12 min | 100 min |

**Table S3. Computational requirements and performance of FastFIB on different hardware configurations.**

Comparison of FastFIB training and inference on three computing platforms: an NVIDIA DGX system equipped with eight A100 GPUs, a professional workstation with four RTX 6000 GPUs, and a laptop with one RTX 3070 Ti GPU. The table summarizes GPU memory, system RAM, CPU cores, batch sizes, and peak GPU memory usage during standard denoising and optional deblurring. Inference performance is reported as total processing time per volume for each hardware configuration, illustrating the computational requirements and portability of FastFIB across systems with different resources.
